# From slides to atlas in minutes: adaptive slide scanning and damage-robust 3D brain registration

**DOI:** 10.64898/2026.12.12.773439

**Authors:** Frank Zamudio, Elizabeth Lekah, Kuenbae Sohn, Adriana Amrein Almira, Ryoma Hattori

## Abstract

Sections on slides remain the most common route to cellular-resolution brain maps, but automatic registration assumes one intact plane per section, and real sections tear, split, and lie face down. Slide scanners also spend a fixed focusing effort on every field, making them slow or inaccurate. We present DEPTH for mouse brain atlas registration and FathomScan for slide imaging. DEPTH replaces the single cutting plane with a dense prediction that gives every point of a section its own atlas coordinate and an estimate of that coordinate’s error. Because manual alignment cannot label damaged tissue, DEPTH learns from synthetic sections cut digitally from the atlas and damaged in the ways real sections are, with exact labels, registers each piece separately, and bends the atlas onto its outline. DEPTH’s single-plane estimate agreed with experts better than they agreed with each other and erred 32% less than existing automatic registration, which erred 11–15 times more on damaged sections. FathomScan images slides by treating focus as a prediction whose error it measures, spending effort only where prediction fails. It delivered sharper, more evenly illuminated, and better-stitched images faster than standard acquisition software or a commercial slide scanner. Together, they turn slides into a quantified 3D brain within minutes with one click.

## Introduction

Thin tissue sections mounted on glass slides are the most widely used preparation in histology. In neuroscience, series of sections imaged whole and placed in a common three-dimensional (3D) atlas underlie brain-wide maps of gene expression, connectivity, and activity^1–4^, the verification of every viral injection, electrode track, and optical implant, and the quantification of pathology and therapeutic delivery in models of disease. Beyond the brain, whole-slide imaging is the basis of digital pathology and of spatially resolved molecular profiling of tissue^5–7^. Whole-organ imaging of cleared or serially sectioned tissue^8–10^ has transformed brain mapping, but it requires dedicated instruments, whereas slides remain the preparation that nearly every laboratory can produce, stain with any antibody or probe, and archive. Yet, the path from a set of slides to quantitative, atlas-registered data is still largely manual. An experimenter finds the tissue, sets the focus, scans and stitches each slide, and then aligns every section to the atlas, a process that scales poorly with the number of animals and restricts most studies to a few brains or a few regions. Two bottlenecks account for this cost, namely the acquisition of focused, stitched images of every section and the registration of every section to the atlas.

The first bottleneck is imaging. Focusing determines both the throughput and the image quality of any scanner, dedicated or built on a motorized research microscope^11,12^ and open control software^13–16^. Existing strategies spend a fixed effort on every field, whether autofocus at every field^17–20^, learned single-frame autofocus^21,22^, focus maps^16,23,24^, or reflection autofocus^23,25^, and they are consequently either slow or inaccurate. The effort that a field actually requires depends on how accurately its focus can be predicted relative to the depth of field, and no existing strategy measures this. Stitching and illumination correction are, in addition, performed only after acquisition^26–34^, which delays the final image and every analysis that depends on it.

The second bottleneck is atlas registration. Interactive tools^35–39^ make alignment systematic, but it remains manual, and volumetric registration^40^ does not apply to sections cut before imaging. DeepSlice^41^ automated placement by regressing one cutting plane from each image, with a network trained on intact sections. That formulation assumes that an image holds one rigid, intact section. Real series violate this assumption. Frontal sections separate into hemispheres and olfactory bulbs that are rotated, mirrored, or displaced, and other sections are torn, incomplete, or mounted face down. Damage is also intrinsic to many of the brains of greatest interest. In models of stroke^42^, traumatic brain injury^43^, and neurodegenerative disease such as Alzheimer’s disease^44^, infarcts, swelling, cavities, and neuronal loss remove or deform tissue. Implanted devices, such as optical fibers, cannulae, gradient-index (GRIN) lenses, prisms, cranial windows, and electrodes, likewise leave tracks, cavities, and compressed tissue, in the very sections used to verify where they were placed. Consequently, the specimens in which brain-wide quantification matters most differ most from the intact sections on which current methods were trained. A single plane cannot fit separated pieces, and robustness to damage cannot be learned from additional data alone, because damaged sections are precisely those for which manual alignment provides no label. Damaged sections are therefore corrected manually or discarded, and they are most frequent where the anatomy is most difficult to register.

Here we present FathomScan and DEPTH, which together remove both bottlenecks (Fig. 1a,b). The user loads the slides and clicks once. Without a starting focus set by hand or a scan area selected, the pipeline finds the tissue, images it, registers every section to the atlas, and returns a quantified 3D brain within minutes, on commercially available hardware and a small computer without a GPU. Each tool replaces a fixed assumption with a measured prediction. FathomScan, which turns a motorized microscope into a whole-slide scanner, treats focus as a prediction whose error it continuously measures, such that its focusing effort follows the predictability of each slide, and it reconstructs the image during acquisition. DEPTH (Damage-robust Estimation of Placement in Three-dimensional Histology) predicts the atlas coordinate of every part of a section together with an uncertainty, whereas earlier methods predict one plane. It obtains the plane geometrically, by a robust fit of those coordinates performed separately for every piece of tissue, such that the network requires no concept of an intact section. It learns from damage that cannot be annotated, using synthetic sections cut from the atlas and damaged in the manner of real sections, in which every pixel retains its exact coordinate. We evaluated each step against references independent of the method under test, namely ground-truth assays for focus and stitching, expert alignments, and a damage benchmark with exact labels. At every step, the pipeline outperformed the specialized tools that it replaces. FathomScan focused three- to sevenfold more accurately than focus maps, stitched more accurately than four offline stitchers, and was 8–12-fold faster than existing acquisition software on the same microscope. DEPTH agreed with expert anatomists better than they agreed with each other, and it registered the damaged sections on which existing automatic registration erred 11–15 times more. Both tools are open source, and DEPTH also runs alone on slide images from any microscope.

**Figure 1.**
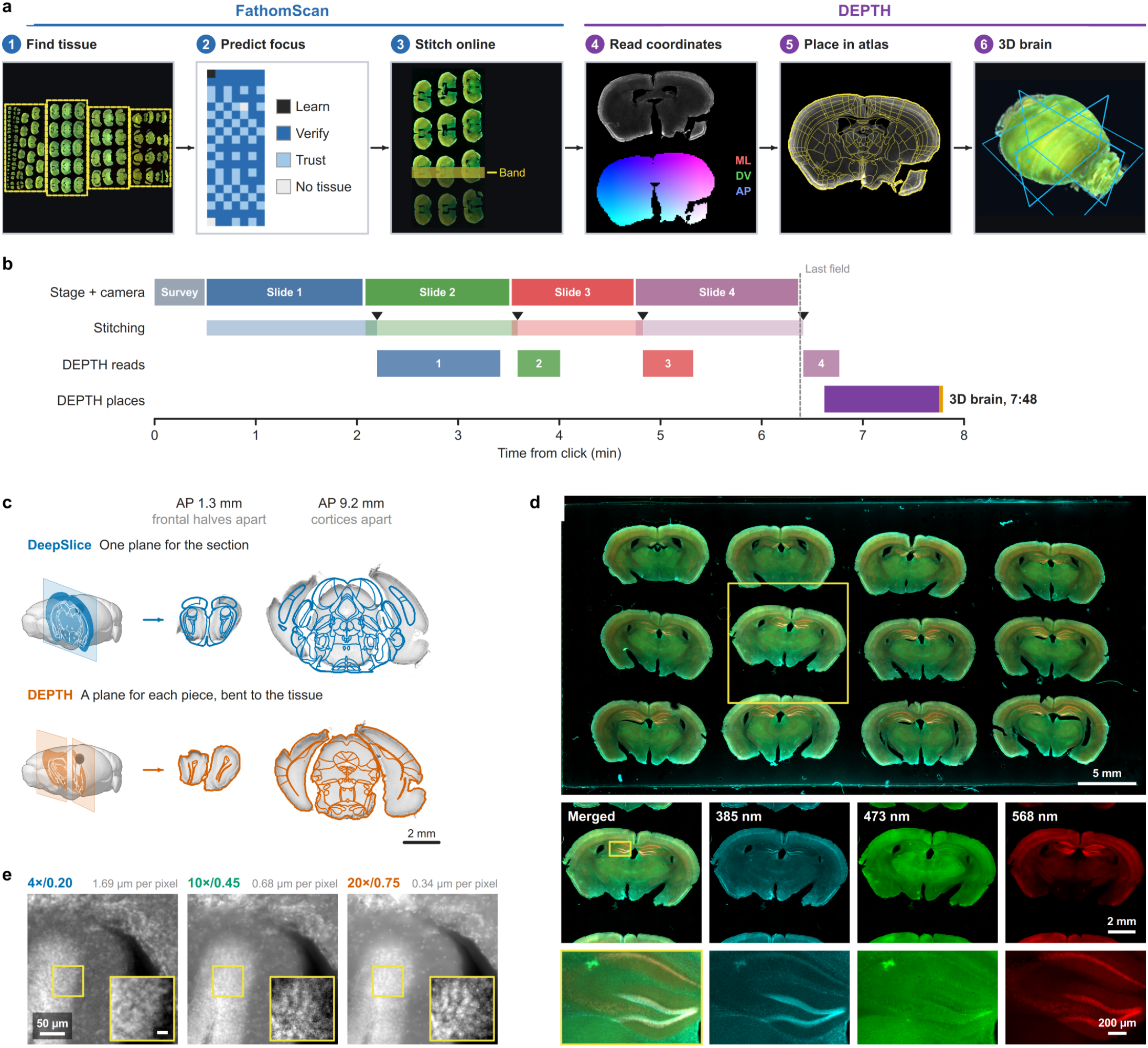
One click takes slides to an atlas-registered 3D brain within minutes. **a**, The pipeline, each step shown by its own output: (1) the slide holder surveyed for tissue; (2) the focus decision at each field of one slide (Fig. 5c); (3) the stitched slide, written band by band during the scan; (4) a damaged section (AP 6.0 mm, hemispheres apart and a fragment) and DEPTH’s reading of it, the atlas coordinate of every part of the tissue (color, ML, DV, and AP); (5) the section placed, the atlas outline fitted to the tissue; (6) the brain rebuilt in atlas space (77 sections). Steps 1–3, FathomScan (blue); 4–6, DEPTH (purple). **b**, A one-click run in time from the click, for a brain of 80 sections on four slides (mini PC, no GPU). Shown are the survey (30 s); the scan of each slide (616 fields, three channels, 5 min 53 s in all; ▾, a slide’s stitched files written); DEPTH reading each slide’s sections behind the scan of the next (colored by slide); and, after the last field, DEPTH placing the series (purple) and the 3D rebuild (orange), 85 s together. The 3D brain was shown 7 min 48 s after the click; three runs on the same slides took 7 min 33 s, 7 min 48 s (shown), and 8 min 06 s. **c**, Two damaged sections (AP 1.3 mm, frontal halves apart; AP 9.2 mm, cortices apart from the brainstem) placed by one plane for the whole section (DeepSlice; blue) and by DEPTH, which gives each piece its own plane and then bends the atlas to the tissue (vermilion). Lines, atlas areas, drawn at a coarser level than the full atlas, without cortical layers. Left, schematics of the two approaches on a deformed brain with an implant track, one flat atlas plane (top) and a plane for each piece with the atlas bent to the tissue (bottom). **d**, A whole slide of twelve coronal sections (168 fields, 1,272 mm², 4×/0.20, 1.69 µm per pixel), with one section and a full-resolution patch, merged and per channel (385 nm, DAPI; 473 nm, GCaMP7s; 568 nm, mRuby3; Camk2a-Cre × Ai203 mouse). **e**, The same 300-µm square at 4×, 10×, and 20×; insets, the boxed 60 µm. Example images throughout. Scale bars, 2 mm (c); 5 mm, 2 mm, and 200 µm (d); 50 µm and, in the insets, 10 µm (e).

## Results

### From slides to an atlas-registered 3D brain in one click

The two tools run as one pipeline on the microscope’s own computer (Fig. 1a,b and Extended Data Fig. 1). DEPTH is also standalone software, which registers slide images acquired on any other microscope system. In the pipeline, the user loads the slides and clicks once, and everything that follows is automatic. No starting focus is set by hand and no scan area is selected. FathomScan finds the focus of the tissue, surveys the slide holder for tissue, scans only the tissue it finds, and writes each slide’s stitched, illumination-corrected image as the scan advances. While the stage moves to the next slide, DEPTH detects the sections on the slide that has just been written, reassembles those that have separated, and registers them to the atlas, assigning each piece of tissue its own plane where a single plane cannot fit all pieces (Fig. 1c). When the last field has been imaged, only ordering the sections, detecting those mounted face down, fitting each outline, and rebuilding the brain in 3D remain. We built it on a Zaber Nucleus microscope, chosen for its modular hardware and open motion library, controlled by a mini PC with a laptop-class processor and no GPU (Methods). It scans whole slides in three channels at 4×, and at 10× and 20× where finer detail is needed (Fig. 1d,e). The following sections examine each part of this pipeline in turn, namely how it registers sections that existing methods cannot, how it focuses, how it reconstructs the image, and how it compares with existing acquisition routes. The final section returns to the pipeline as a whole.

### DEPTH agrees with experts better than experts with each other

Automatic registration has until now required a network to produce one output per image, the cutting plane^41^. This presumes that the image contains one intact section and that the section has the same shape as the atlas brain. Neither assumption holds in practice. Sections are often damaged, and even intact brains differ slightly in shape between animals, and the atlas cut along a single plane therefore cannot match such a section exactly. DEPTH poses the problem differently. Its section network, DEPTH-section, a convolutional encoder–decoder^45^, predicts for every part of the tissue its 3D coordinate in the Allen Mouse Brain Common Coordinate Framework^4^, the expected size of its own error, and the side of the midline the tissue resembles (Fig. 2a). Predicting where each point of an image lies in a reference space is established in computer vision^46,47^. Here, it extends the capability of registration in three ways. First, the network requires no concept of an intact section. An isolated hemisphere or olfactory bulb is assigned to the corresponding part of the atlas. Second, the plane is not learned but computed by a robust fit of the predicted coordinates and can therefore be computed for every separate piece of tissue (Fig. 2b and Extended Data Fig. 2a), and a piece that is rotated, mirrored, or face down is fitted in the same way as any other. Third, the fit weights every prediction by the network’s own uncertainty, such that tissue that is ambiguous, or that the network predicts poorly, contributes little. The predicted uncertainty increased with the actual error (the distance from the true atlas coordinate), point by point and section by section (Fig. 2c). DEPTH-section reads one section at a time. A slide, however, carries many sections, and the pieces of a damaged section lie apart on the glass, where proximity alone does not show which pieces belong together. The tissue on a slide must therefore be grouped into sections before any section is read. A second network, DEPTH-slide, performs this grouping first, with the corresponding prediction at the level of the slide. Every tissue pixel of a slide predicts the center of its section, and the pieces of one section are therefore grouped regardless of the distance between them (Fig. 2d). After placement, DEPTH bends the atlas onto the outline of each section, which accommodates the differences in shape between animals (described below). Dense prediction requires dense labels, and for damaged tissue no manual alignment provides them. We therefore generated the damage. DEPTH-section was trained on 14,845 registered Allen sections^1,2^ together with 42,000 synthetic sections cut from the atlas at random planes, rendered as fluorescence images and then split, rotated, mirrored, torn, perforated, and warped as sections are on a slide. Because the same damage is applied to the image and to its coordinates, every pixel retains its exact label, regardless of the damage to the surrounding section (Fig. 3a and Extended Data Fig. 3). Three-quarters of each training batch were synthetic, and most of the real sections were damaged in the same way when sampled. Both choices were necessary. The same network trained without the generated damage erred 4.5–11 times more on separated hemispheres, sections in four pieces, a single hemisphere, or a wedge of tissue (medians of 958–2,269 µm against 187–214 µm on the damage benchmark described below), although on intact sections its error increased only slightly (203 against 170 µm). With the dense output replaced by a head that regresses one placement per image, on the same encoder and training data, sections in separate pieces could not be placed at all (3,764–4,255 µm against 192–204 µm; Fig. 3b; the three networks were scored identically, Methods).

**Figure 2.**
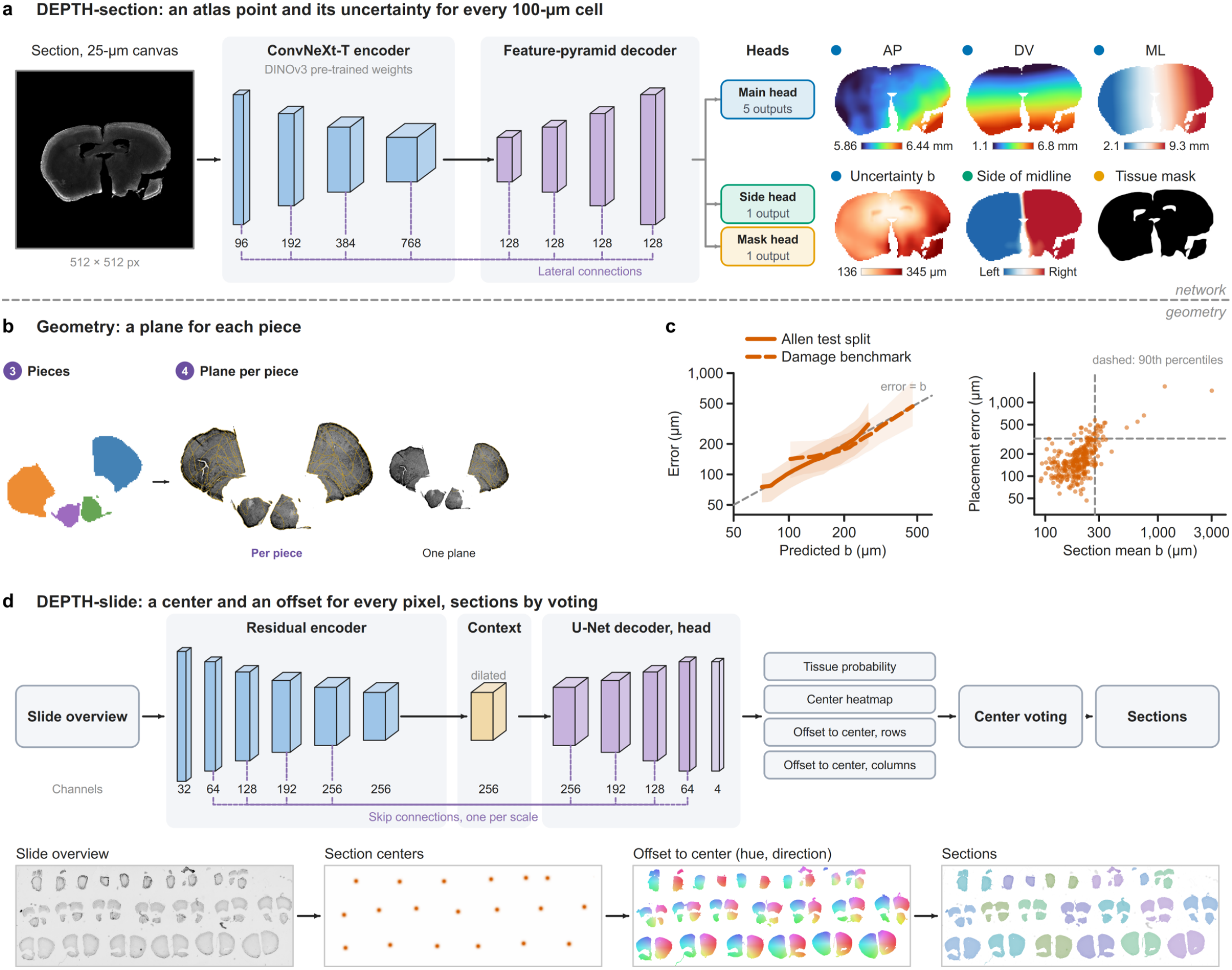
Dense coordinate prediction frees registration from the single cutting plane. **a**, DEPTH-section. A section at 25 µm per pixel on a 512 × 512 canvas passes through a ConvNeXt-Tiny encoder (initialized from DINOv3’s pre-trained weights) and a feature-pyramid decoder, joined by lateral connections, to three heads, the main head (the AP, DV, and ML atlas coordinate of every part of the tissue and the scale *b* of its error), the side head (the side of the midline the tissue resembles), and the mask head (tissue). Right, the six maps for one section (AP 6.0 mm, hemispheres apart); the dot beside each map is the color of its head. The network ends at the dashed line. **b**, The plane is computed, not learned. The tissue is divided into pieces (tissue apart, or touching where neighboring predictions’ atlas points jump by more than 350 µm) and a robust plane is fitted to each piece’s coordinates, every prediction weighted by its uncertainty. Per piece, this image’s error was 198 µm; with one plane for the image, 2,035 µm (the four-piece example of Fig. 4a). **c**, The predicted uncertainty tracks the actual error. Left, coordinate error against *b* for single predictions in 20 equal-count bins; lines, medians; bands, quartiles; solid, the Allen test split (the 1,635 of its 1,932 images kept by the label cleaning used in training; 6.8 million predictions; Spearman ρ = 0.63); dashed, the damage benchmark (7.8 million predictions; ρ = 0.38); gray dashed, error equal to *b*. Right, each section’s placement error against the mean *b* of its predictions on the expert ground truth (315 sections; ρ = 0.56); dashed, 90th percentiles; 9 of the 16 sections with the largest error are among the 16 with the highest *b*, which erred by a median 379 µm against 151 µm for the rest. Log axes. **d**, DEPTH-slide groups the tissue on a slide into sections. The slide overview (25 µm per pixel) passes through a residual encoder, dilated context blocks, and a U-Net decoder with skip connections to four maps, tissue probability, a heatmap of section centers, and each pixel’s offset to its section’s center, in rows and in columns. The pixels vote for centers, and each piece of tissue goes to the section most of it voted for. Below, one of our slides (19 sections), with the overview, centers, offsets (hue, direction), and the sections after voting. Numbers under the networks, channels. Example images throughout. Details in Extended Data Figs. 2 and 5.

**Figure 3.**
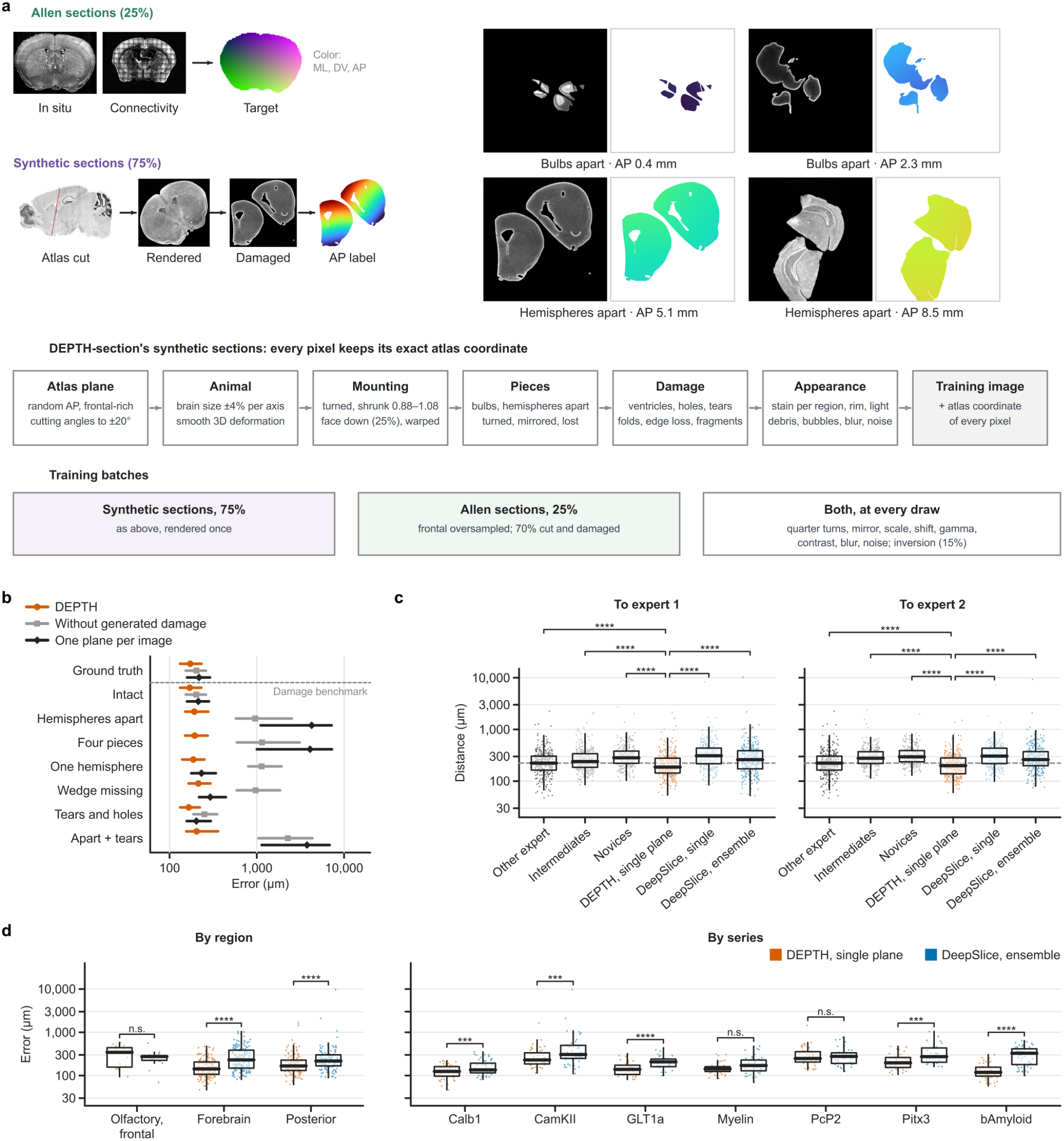
Trained on synthetic damage, DEPTH agrees with experts better than they agree with each other. **a**, Training data. Top left, 14,845 registered Allen sections with the atlas point of every part of the tissue as the target (color, ML, DV, and AP), 25% of each batch. Below, 42,000 synthetic sections, 75%, each an atlas plane cut at a random position and angle, rendered as a fluorescence image and damaged as sections are on a slide, the same operations applied to the image and to its coordinates, such that every pixel keeps its exact label. Right, four synthetic sections beside their AP labels. Middle, the generator’s steps; bottom, how batches are mixed. **b**, Ablations. Placement error of DEPTH’s network (vermilion circle), of the same network trained without generated damage (gray square), and of a network with one plane per image in place of the dense output (black diamond), scored identically (Methods) on the expert ground truth (315 sections; above the dashed line; medians 172, 204, and 218 µm) and the seven damage types of Fig. 4a (314–315 images each, per piece). Markers, medians; bars, quartiles; log axis. Every difference from DEPTH, paired two-sided Wilcoxon signed-rank test, P < 10⁻¹¹ (16 tests). **c**, Distance to each expert on DeepSlice’s released ground truth (315 sections, 7 brains; never used in training), per section, from each route to expert 1 (left) and expert 2 (right): the other expert (median 223 µm), the intermediate operators (239 and 277 µm), the novices (283 and 295 µm), DEPTH’s single-plane estimate (187 and 199 µm), and DeepSlice 1.2.8, one network (310 and 305 µm) and its ensemble (260 and 261 µm); dashed, the experts’ disagreement. **d**, Per-section error of DEPTH’s single-plane estimate and DeepSlice’s ensemble against the two experts’ mean, by region (olfactory and frontal, 15 sections; forebrain, 168; posterior, 132) and per series. Its median was lower in all seven brains (sign test P = 0.016); in olfactory and frontal sections no difference was detectable. DEPTH as it runs after a scan, Extended Data Fig. 4. In c and d, boxes are quartiles and median; whiskers, 1.5 times the interquartile range (log values); points, sections; log axes; brackets, DEPTH’s single-plane estimate against each route (****, P < 0.0001; ***, P < 0.001; n.s., not significant; two-sided Wilcoxon signed-rank paired by section, Holm-corrected within each panel; Supplementary Table 1).

On the expert-aligned ground truth released with DeepSlice^41,48^, which DEPTH never saw in training, DEPTH’s single-plane estimate (the plane it gives each section, before any piece is fitted separately or the atlas is bent to the tissue) lay closer to each of two expert anatomists than the experts were to each other, closer than intermediate and novice operators, and erred 32% less than DeepSlice against the experts’ mean (medians of 155 and 229 µm; 315 sections). It erred less than DeepSlice in all seven brains, with its largest gains on the least accurate sections, which a user would otherwise have to identify and correct (Fig. 3c,d). As it runs after a scan, with a plane for each piece and the atlas bent to the tissue, DEPTH erred by 169 µm on the 313 sections in which it found tissue (Extended Data Fig. 4). We attribute the difference to the reference, one linear plane per section, which cannot credit a placement that follows the tissue more closely than a plane does. DEPTH places a section in about half a second on a CPU.

### DEPTH registers damaged sections where single planes fail

Robustness to damage has until now been demonstrated only by example because damaged sections have no ground truth. We built a benchmark that provides one. Each of DeepSlice’s test images was cut and damaged as sections are damaged on a slide, with every pixel retaining its exact atlas label (Fig. 4a). Damage had little effect on DEPTH but caused single-plane placement to fail. With hemispheres separated and rotated, sections in four pieces, a single hemisphere, or 30–60% of the tissue missing, DeepSlice erred 11–15 times more than DEPTH (Fig. 4b). Two factors account for this improvement, and the benchmark separates them. Forced to give one placement per image, as a single-plane method must, DEPTH still erred by a median of 405–488 µm on sections in separate pieces, where DeepSlice erred by 2,620–2,770 µm, indicating that its predicted coordinates remain usable when the section is not intact. Placing each piece separately then reduced the error to 184–192 µm, close to that of intact sections (167 µm; Fig. 4c). For each piece, DEPTH also reports its side of the brain, whether it is olfactory bulb, and how complete it is, which downstream analysis needs to assign cells to hemispheres (Extended Data Fig. 2b–d).

**Figure 4.**
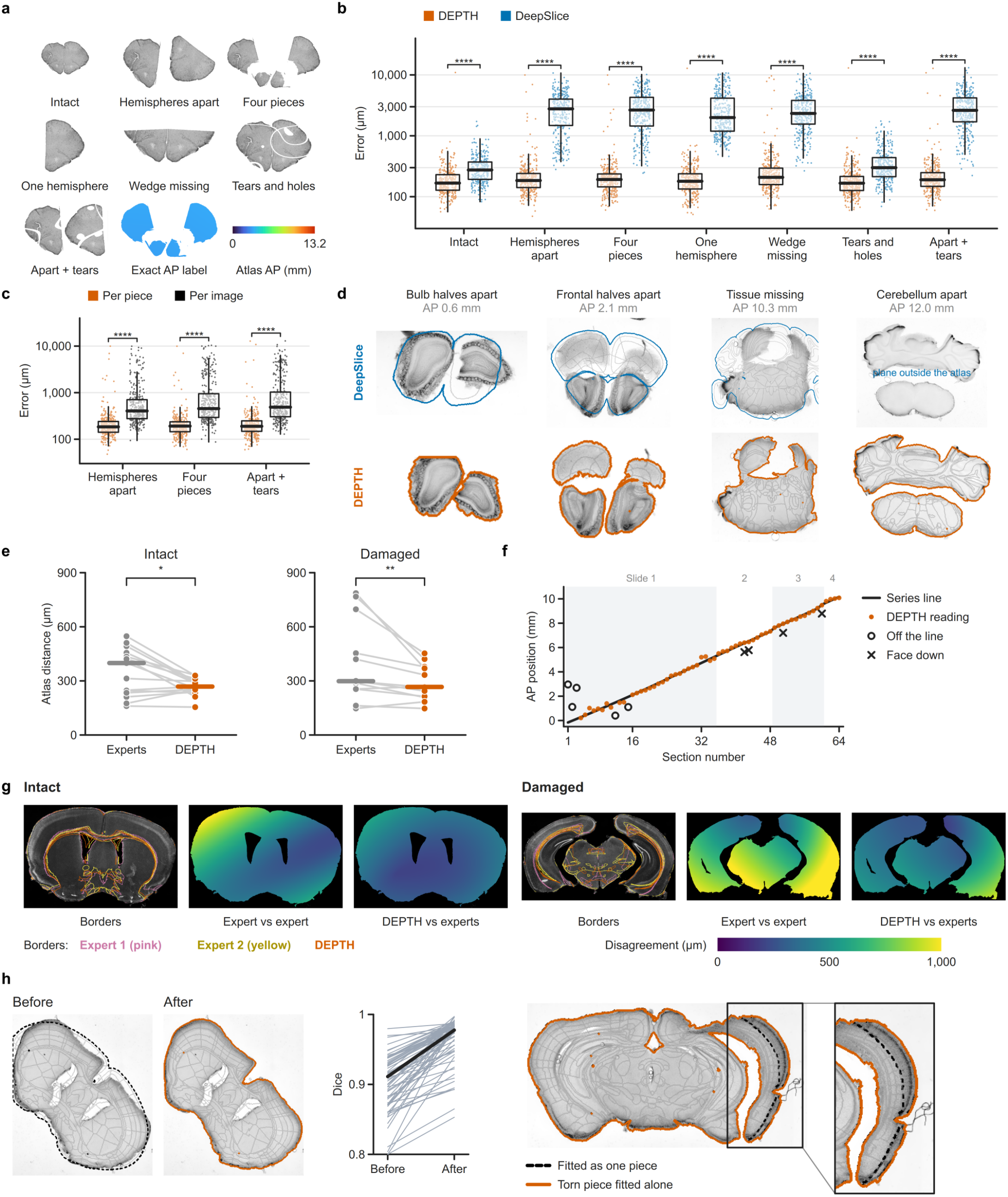
DEPTH registers damaged sections on which single-plane registration fails. **a**, The damage benchmark on one of DeepSlice’s 315 test images, with the seven types (intact; hemispheres apart, turned, some face down; four pieces; one hemisphere; a wedge of 30–60% of the tissue missing; tears and holes; hemispheres apart with tears and holes), and the exact atlas label every pixel keeps (AP shown). **b**, Error by damage type for DEPTH-section (vermilion; each pixel scored with the placement of its piece) and DeepSlice 1.2.8 (blue; one placement per image); 314 images per type. Medians in the order drawn, DEPTH 167, 184, 192, 179, 208, 167, and 190 µm; DeepSlice 274, 2,770, 2,650, 1,990, 2,330, 300, and 2,620 µm. **c**, DEPTH-section scored per piece (vermilion) and with one placement per image (black), for the three types with separate pieces; medians 184, 192, and 190 µm against 405, 455, and 488 µm. In b and c, boxes are quartiles and median; whiskers, 1.5 times the interquartile range (log values); points, images; log axes; brackets, paired by image (****, P < 0.0001; two-sided Wilcoxon signed-rank, Holm-corrected within each panel; Supplementary Table 1). **d**, Four damaged sections of one of our brains, each with DeepSlice’s single plane (top, blue; ensemble, angles shared across the series, even spacing) and DEPTH’s placement (bottom, vermilion). The sections have bulb halves apart (AP 0.6 mm), frontal halves apart with the bulbs detached (2.1 mm), tissue missing (10.3 mm), and the cerebellum apart (12.0 mm). DeepSlice failed to place the atlas on the AP 12.0 mm section. **e**, Agreement with experts on 27 sections of one of our brains, from the olfactory bulbs to the posterior brain, each placed by hand by two of four experts blind to DEPTH. The distance is between the atlas points that two placements give each pixel of the tissue, median over the section, with each placement’s planes alone (each expert’s plane; DEPTH’s plane for each piece, without the outline fit): from one expert to the other (gray) and from DEPTH to the experts (vermilion; the mean of its distances to the two). Lines pair sections; bars, medians. Intact sections (n = 15): experts 399 µm, DEPTH 268 µm (P = 0.030). Damaged sections (in two or more pieces of at least 2 mm², or torn within one piece; n = 12): 298 and 266 µm (P = 0.0049). Two-sided Wilcoxon signed-rank test, paired by section (*, P < 0.05; **, P < 0.01; Supplementary Table 1). **f**, A whole brain’s series of 64 sections on four slides, each section’s AP position against its number; dots, DEPTH’s readings; line, the series line; open circles, the 5 sections flagged off the line; crosses, the 4 found face down. **g**, One intact and one damaged section from e. Left, the final atlas borders, expert 1 (pink) and expert 2 (yellow) after their adjustments by hand and DEPTH (vermilion) after its outline fit. Middle and right, the distance at each pixel between the experts’ planes and from DEPTH’s plane to the experts’ planes, as scored in e, on one color scale. **h**, The outline fit. Left, a section (AP 5.2 mm) before (dashed) and after (vermilion) the atlas outline is bent onto the tissue’s edge (Dice 0.928 and 0.989). Middle, Dice per section before and after (64 sections; thick line, medians, 0.911 and 0.978). Right, a piece torn partly away (AP 8.1 mm) fitted with its own part of the atlas (vermilion; Dice 0.990), against the atlas fitted to the section as one piece (dashed; 0.966). Example images in a, d, g, and h.

The same was true of real slides. On damaged sections from the mouse brains imaged here, with bulb halves or hemispheres separated, tissue missing, or the cerebellum detached, DEPTH placed each piece of tissue with its own part of the atlas, where DeepSlice gave the image one plane (Fig. 4d). We then compared DEPTH with experts on 27 sections of one of our brains, from the olfactory bulbs to the posterior brain, each placed by hand by two of four experts blind to DEPTH. On both intact and damaged sections, DEPTH agreed more closely with the experts than the two experts agreed with each other (median distances 268 against 399 µm on 15 intact sections and 266 against 298 µm on 12 damaged sections; Fig. 4e,g). DEPTH-slide groups the pieces of tissue on a slide into sections in a single pass, regardless of the distance between the pieces (Fig. 2d and Extended Data Fig. 5). Across a series, DEPTH places all sections on one cutting angle and a smooth curve along the brain, flags sections that deviate from it, detects sections mounted face down, and recognizes the two hemispheres of one section (Fig. 4f). DEPTH then bends the atlas outline onto the edge of the tissue, each hemisphere on its own where they lie apart, and fits a piece torn partly away with its own part of the atlas (Fig. 4h).

### FathomScan’s predictive focusing outperforms autofocus and focus maps

The registration described above depends on whole-slide images that are in focus, stitched, and evenly illuminated, and acquiring such images is the other bottleneck. FathomScan acquires them on a motorized microscope, and we turn to it here, beginning with focusing, which determines both the speed and the quality of a scan. We first asked how much focusing a slide requires. A slide cannot be imaged at a single focal height, because the thickness of brain sections is not uniform, either within a section or between sections, and the height of best focus therefore changes from field to field. Measured at every tissue field of a whole slide, the in-focus surface deviates from the slide’s median height by much more than the depth of field, but it is spatially smooth, with the height difference between two fields growing with their distance (Fig. 5a,b). A field’s focus is therefore predictable from its neighbors, and the depth of field decides whether the prediction is sufficient. At 4× most fields can be predicted into focus, but at 10× and 20× few can (Fig. 5b). Focus effort is thus a property of the specimen and the objective together, and any strategy that spends a fixed effort per field is either wasteful or inaccurate.

**Figure 5.**
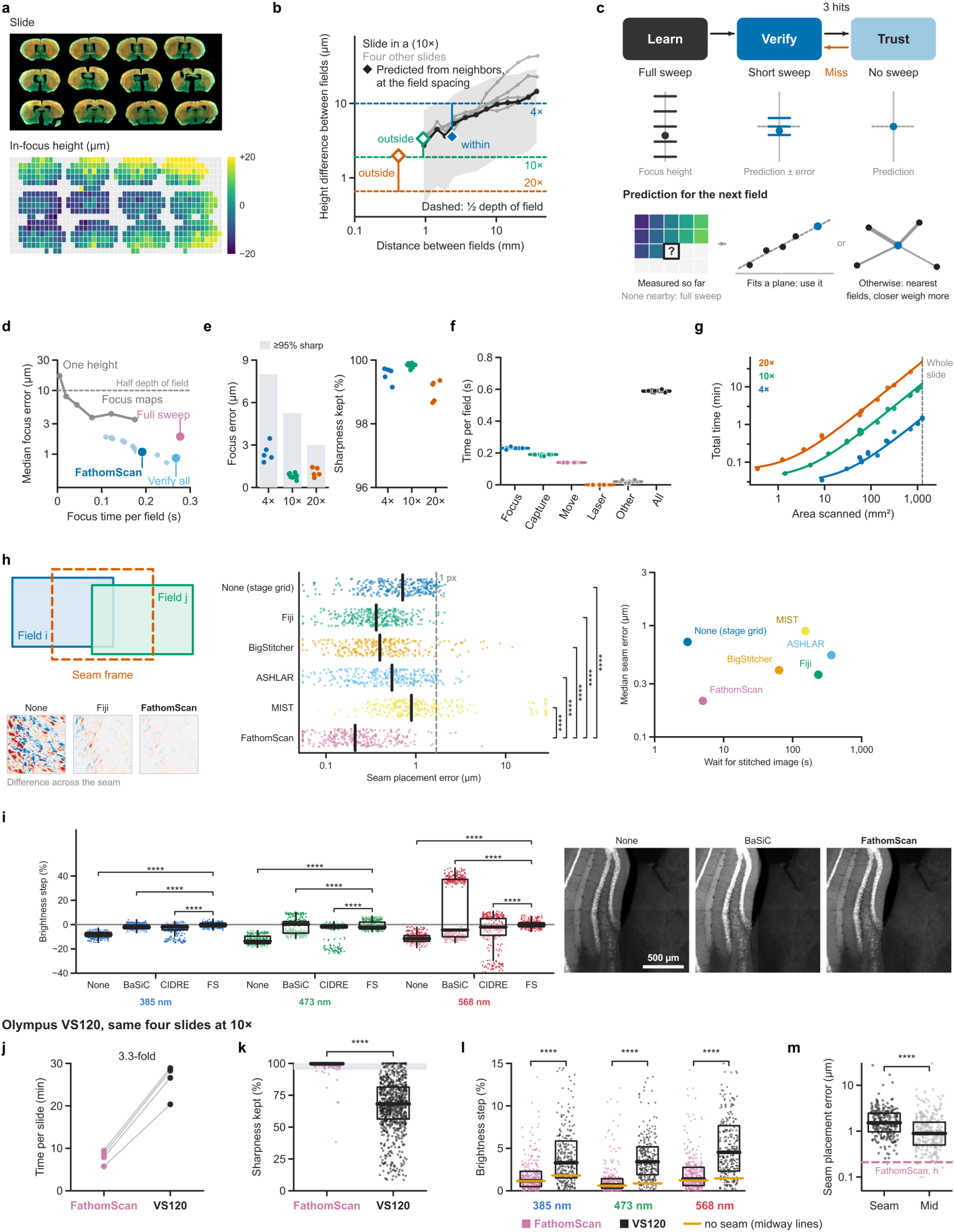
FathomScan focuses and stitches more accurately than existing methods, and finishes the image with the scan. **a**, A whole slide scanned at 10× and the in-focus height measured at each tissue field, relative to the slide’s median (gray, no tissue or no sweep). **b**, Height difference between two fields against their distance; black, the slide of a (10×; median per bin; band, 10th–90th percentiles); gray, four other slides. Dashed, half the depth of field (±10, ±1.9, and ±0.66 µm at 4×, 10×, and 20×); diamonds, the median error of predicting a field from its neighbors at each objective’s field spacing, filled when within half the depth of field and open when outside. **c**, The controller. A field is learned with a full sweep, verified with a short sweep about its predicted height, or trusted and imaged without a sweep; trusted fields are audited, and a miss returns the controller to verifying (Methods). **d**, Median focus error against focus time per field, replayed on saved z-stacks (dashed, half the depth of field) for one height; focus maps of 2 × 2 to 6 × 6 points; every combination of trust tolerance and audit interval (pale); the default (FathomScan); verifying every field; and a full sweep at every field. **e**, On the microscope at each objective. Left, median focus error of each scan against its z-stack ground truth (shaded, half the range of heights over which a field keeps ≥95% of its best sharpness); right, the sharpness of the images as a share of the best their z-stacks offer. Points, scans. **f**, Time per field by phase; points, ten whole-slide scans. **g**, Time from start to stitched images against the area scanned at 4× (27 scans), 10× (18), and 20× (15); lines, a start-up time plus a cost per mm²; filled dots, four whole slides at 10× not in the fit; log axes. **h**, Seams. Left, the ground truth, one frame centered on each seam (Methods), and the difference across one seam with the fields placed by the stage grid alone (None), by Fiji, and by FathomScan. Middle, placement error of each method on the same 285 seams; points, seams; bars, medians (0.71, 0.36, 0.40, 0.54, 0.89, and 0.21 µm, in the order drawn); dashed, one pixel. Right, median seam error against the wait from the last field to a stitched image (BigStitcher, registration alone). **i**, Flat field. Brightness step across every seam of two held-out scans, per channel (n = 384 per box), with no correction, BaSiC, CIDRE, and FathomScan’s references (FS); boxes, quartiles and median; whiskers, 1.5 times the interquartile range. Right, example images where four fields meet (568 nm; scale bar, 500 µm). **j**–**m**, An Olympus VS120 on the same four slides at 10×, with the same exposures, running its fully automatic workflow. **j**, The time to a stitched three-channel image per slide (lines join a slide). **k**, The sharpness kept, each image’s Brenner measure as a share of the best in its own instrument’s z-stack, for FathomScan’s fields (n = 516) and the VS120’s tissue blocks (n = 844; shaded, ≥95%). **l**, The size of the brightness step across seams in each instrument’s delivered image, per channel, with the median of the same measure at lines midway between seams, where there is no seam (orange lines; about 3,450 seams per box for FathomScan and 6,900 for the VS120, 300 drawn, those above 15% not drawn). **m**, The VS120’s seam placement error against its z-stacks (Seam, n = 237) with the same measure at midway lines, the method’s floor (Mid, n = 253); dashed, FathomScan’s median from h. In k–m, boxes are quartiles and median; points, fields, blocks, or lines. Brackets in h and i, each method against FathomScan, paired by seam (two-sided Wilcoxon signed-rank), Holm-corrected within each panel; in k–m, FathomScan against the VS120 or, in m, the VS120’s seams against midway lines, unpaired (two-sided Mann–Whitney U), Holm-corrected over their five tests; ****, P < 0.0001 (Supplementary Table 1).

FathomScan therefore treats focus as a prediction whose error it continuously measures (Fig. 5c). A field without measured neighbors is learned with a full sweep, a series of images through a wide range of heights, and any other is verified by a short sweep about its predicted height that extends only as far as recent prediction errors require. After consecutive successes, fields are trusted and imaged without sweeping, while audits keep measuring the error and a single miss withdraws trust. The controller needs no model of the specimen and no pre-scan map, and neighboring fields predicted focus better than the microscope’s reflection autofocus (Extended Data Fig. 6). To compare strategies on identical data, we replayed its unmodified code on saved z-stacks, images of each field at many heights, and the replay reproduced the instrument’s behavior (Extended Data Fig. 7b). In the replay, it was more accurate than sweeping every field at two-thirds of the focus time, and three- to sevenfold more accurate than focus maps (Fig. 5d and Extended Data Fig. 7a). We then tested the controller on the microscope at each objective (Fig. 5e). At 4×, it kept 97% of tissue fields within the depth of field while taking about two focus frames per field. At 10× and 20×, the depth of field is thinner than the tissue, and focus was therefore judged by the sharpness of the images. These images retained 99% or more of the sharpness of the best plane in a z-stack of the same field, including on four whole slides at 10×.

### FathomScan delivers stitched, evenly illuminated images faster and more accurately than existing tools

FathomScan registers every seam, where two neighboring fields overlap, as soon as both of its fields are on disk and writes the corrected, stitched image during the scan (Methods), and its time from start to stitched images grew linearly with the area scanned at every objective (Fig. 5f,g). Scored against one extra frame centered on every seam, a ground truth independent of any stitcher, it placed neighboring fields within an eighth of a pixel, more accurately than Fiji, BigStitcher, ASHLAR, and MIST^26–29^ given the same tiles, and its image was complete seconds after the last field (Fig. 5h and Extended Data Fig. 8). FathomScan also corrects uneven illumination during the scan, with reference images measured once per objective on a uniform fluorescent slide. We tested this correction on scans that had not been used for any calibration and measured the step in brightness that remained at each seam between neighboring fields. The step averaged 1.5–3.3% across channels, less than after correction with the retrospective methods BaSiC^32^ and CIDRE^33^ in every channel (Fig. 5i). No FathomScan seam exceeded a 10% step, whereas CIDRE left 14–23% of seams above it.

We then compared FathomScan with an independent commercial system, an automated slide scanner with its own optics, focusing, stitching, and illumination correction. On the same four slides at 10× and with the same exposures, an Olympus VS120 running its fully automatic workflow took 3.3-fold longer than FathomScan to deliver a stitched three-channel image (104 against 32 min for the four slides; Fig. 5j). Its images kept a median 68% of the best sharpness available in its own z-stacks, against 99.8% for FathomScan, and 8% of its tissue fields reached 95% of that sharpness, against 98% (Fig. 5k). Where its z-stacks bracketed focus, 31% of its fields lay within its depth of field, against 83% for FathomScan, and the focus map that set the center of each of its z-stacks was a median 11 µm from focus, against 0.9 µm for FathomScan’s scan, by the same ground truth (Extended Data Fig. 9e). Its seams were misplaced by a median 1.5 µm, against 0.21 µm for FathomScan (Fig. 5m). In each instrument’s delivered image, the VS120’s seams changed the brightness by a median 3.3–4.5% across the three channels, against 0.7–1.4% for FathomScan’s, about the same as the change at lines midway between seams, where there is no seam (Fig. 5l). On the same microscope, FathomScan imaged and stitched a whole slide 8–12-fold faster than Micro-Manager^13,14^, the open-source microscope-control software, and the vendor’s own acquisition software, whose laser autofocus tracks a reflection rather than the tissue and left their fields 14–26-fold further from focus (Extended Data Fig. 9).

### One click in FathomScan yields a quantified 3D brain within minutes

Run together, the two tools require no user intervention between loading the slides and the result. From a single click, four slides of mouse brain sections (80 sections) became an atlas-registered 3D brain in 7.8 ± 0.3 min (mean ± s.d., three runs; Fig. 1b). Across the five series run from one click (47–80 sections; Methods), from a series of the posterior forebrain and midbrain to whole brains from the olfactory bulb to the cerebellum, every section was placed, and in three runs on the same slides, the pipeline placed the same sections each time (Methods).

The output is quantitative. For each section, region, and hemisphere, the pipeline writes areas, channel intensities, cell counts, and marker-positive densities (Methods), and the series rebuilt in atlas space can be inspected in sagittal and horizontal slices as well as in the coronal plane in which it was cut, and measured in 3D (Fig. 6a,b). As an example, we quantified a viral injection aimed at the cingulate areas Cg1 and Cg2. The volume, center, hemispheric balance, coverage of the target, and spill into neighboring areas were available region by region (Fig. 6d). None of these steps required a GPU. DEPTH processes each slide during the scan of the next, and the steps after the last field take about a minute (Fig. 6c).

**Figure 6.**
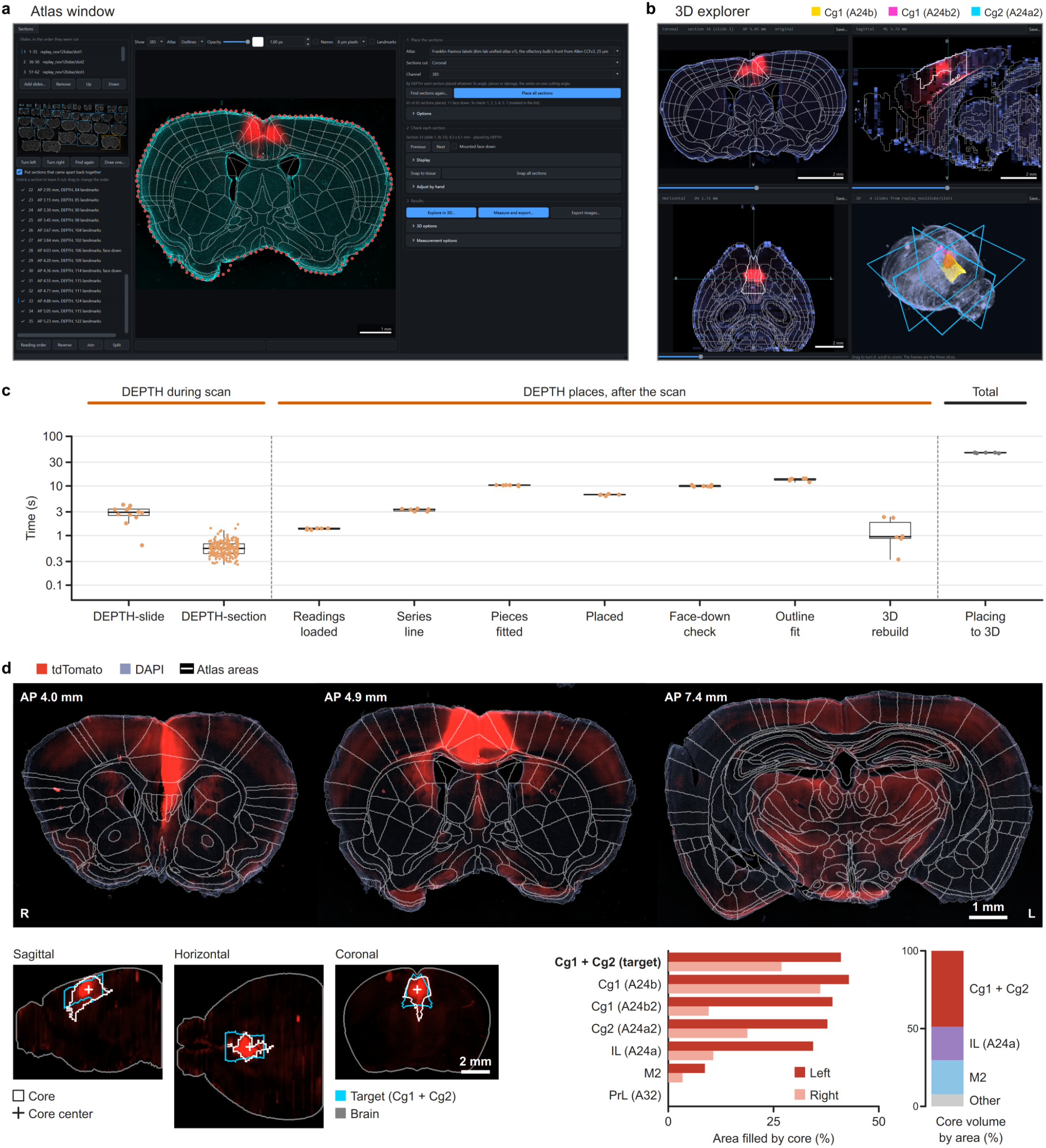
One click from four slides to an atlas-registered, quantified 3D mouse brain. **a**,**b**, A whole brain injected in both hemispheres with AAV1-S5E2-ChrimsonR-tdTomato, which expresses tdTomato in parvalbumin interneurons, aimed at Cg1/Cg2 (Methods), scanned at 4× (DAPI and tdTomato), 65 coronal sections on four slides, all placed by DEPTH; from the click to the 3D brain took 7 min 14 s. **a**, The atlas window, with the series and a section near the injection’s center (AP 4.9 mm) with the atlas fitted. **b**, The reconstruction in atlas space, as sagittal and horizontal slices and a 3D view, with the target areas and the injection’s center (crosshair). **c**, Time on the scanner’s mini PC (6 cores, no GPU). Left, DEPTH behind the scan, DEPTH-slide per slide (12 slides; median 2.9 s) and DEPTH-section per section (217 sections; 0.55 s). Middle, each step after the last field for a brain of 64 sections (6 runs), readings loaded (1.4 s), series line (3.4 s), pieces fitted (10 s), sections placed (6.7 s), face-down check (9.8 s), outline fit (14 s), and 3D rebuild (0.95 s). Right, from placing to the 3D brain (47 s). Boxes, quartiles and median; whiskers, 1.5 times the interquartile range (log values); points, slides, sections, or runs; log axis. **d**, The injection. Top, three sections (AP 4.0, 4.9, and 7.4 mm), tdTomato (red) over DAPI, with the registered atlas areas (white). Bottom left, the series in atlas space, tdTomato’s mean along each axis, with the target (Cg1 + Cg2, cyan), the injection’s core (white, voxels above five times background; 2.5 mm³, 66% in the left hemisphere) and its center (cross; AP 5.12 mm, DV 1.72 mm). Bottom middle, the share of each area the core fills, left and right: Cg1 + Cg2, 41% and 27%; Cg1 (A24b), 43% and 36%; Cg1 (A24b2), 39% and 10%; Cg2 (A24a2), 38% and 19%; IL (A24a), 34% and 11%; M2, 9% and 3%; PrL (A32), 0% and 0%. Bottom right, where the core lies: Cg1 + Cg2, 49%; IL, 22%; M2, 22%; other areas, 8%. Areas, Franklin–Paxinos names (atlas numbers in brackets). One brain without an uninjected control; values are therefore relative and include autofluorescence. Scale bars, 1 mm (a); 2 mm (b); 1 mm (d, sections) and 2 mm (d, projections).

## Discussion

FathomScan and DEPTH remove the two manual bottlenecks of slide-based brain mapping, the acquisition of focused, stitched images and the registration of every section to an atlas. The user loads the slides and clicks once. Without a starting focus set by hand, a scan area selected, or any further intervention, slides became an atlas-registered and quantified 3D brain within minutes, less than 8 min for a brain of 80 sections, on commercially available hardware and a computer without a GPU. Automation did not come at the cost of quality. Each stage of the pipeline outperformed the specialized tools that it replaces. FathomScan focused three- to sevenfold more accurately than focus maps, and more accurately than a sweep at every field in two-thirds of the focus time. It placed neighboring fields within an eighth of a pixel, more accurately than four offline stitchers, left smaller steps in brightness at the seams than retrospective illumination correction, and delivered the finished image seconds after the last field. On the same microscope, it was 8–12-fold faster than existing acquisition software, which left fields 14–26-fold further from focus. DEPTH agreed with expert anatomists better than they agreed with each other and erred 32% less than existing automatic registration, which erred 11–15 times more on damaged sections.

Two ideas account for these gains. For registration, the advance is a change in what the network is asked to predict. Earlier automatic methods regress one cutting plane per image and therefore fail when a section is not one intact plane. DEPTH predicts the atlas coordinate of every part of the tissue together with its uncertainty and leaves the plane to geometry. Every piece of a section is consequently placed according to its own content, and sections that were previously corrected by hand or discarded can enter the analysis. Because DEPTH was closer to each expert than the experts were to each other, atlas registration need no longer be limited by the agreement between the people who perform it. The training strategy is more general still. Damage that cannot be annotated can be generated on a reference volume, with labels that remain exact. The same strategy extends to other cutting planes, ages, and species for which a reference volume exists, and the uncertainty predicted at every point indicates where a placement should not be trusted.

For imaging, the advance is a principle that holds for any slide scanner. The cost of focusing is set not by the autofocus method but by how predictable the in-focus surface is relative to the depth of field of the objective. A controller that measures its own prediction errors spends effort only where prediction fails and requires neither a model of the specimen nor a pre-scan map, and it thereby exceeds, in both speed and accuracy, strategies that spend a fixed effort at every field. The principle also explains why focus maps, the strategy of most commercial scanners, reach a plateau in accuracy. On the same slides and at the same exposures, a commercial scanner that relies on a focus map took 3.3-fold longer, and its images kept about two-thirds of the sharpness available. Nothing in the controller is specific to brain tissue. It applies wherever focus can be scored, including sections prepared for pathology, developmental biology, and spatial omics.

Together, the two tools change what a histology experiment can be. Because the registered image exists when the scan ends, measurement begins at once, and the first pass could direct the next. Regions identified in the atlas-registered overview could be revisited automatically at higher magnification, which would bring adaptive microscopy^49,50^ to histology. The ground-truth assays and the damage benchmark introduced here also give the field a means to measure, rather than assume, the focus and stitching of any scanner and the robustness of any registration method.

Both tools are open and designed to be adopted widely. The system combines commercially available hardware, a computer without a GPU, and free software. FathomScan’s hardware layer is small and separate, such that other motorized microscopes require only new drivers, and DEPTH is independent software that registers slide images from any microscope, fluorescence or bright field, including archived slides. At minutes per brain, a cohort of tens of animals can be imaged and registered within a day on one instrument. Brain-wide comparison between genotypes, treatments, or disease stages, in a common coordinate space, thereby becomes a routine experiment for any laboratory.

## Methods

### Animals and specimens

All animal procedures were approved by the Institutional Animal Care and Use Committee of the University of Florida. Adult mice (older than postnatal day 60) of both sexes were used. Sections came from Camk2a-Cre (JAX:005359)^51^ × Ai203 (JAX:037939)^52^ mice (for example, the slide images of Fig. 1) and from Camk2a-Cre × TIGRE2-RiboL1-jGCaMP8s-IRES-tTA2 (JAX:039267)^53,54^ mice. For Fig. 6, a mouse of the latter cross was injected with AAV1-S5E2-ChrimsonR-tdTomato^55^ into the anterior cingulate cortex of both hemispheres (0.6 mm anterior and 0.3 mm lateral to bregma, 1.0 mm below the brain surface; 200 nl per hemisphere). Two brains (the 64-section series and the 80-section series used for the repeat runs; Whole-brain series) came from Camk2a-Cre × Ai236 (JAX:041029) mice. Mice were deeply anesthetized with isoflurane and ketamine/xylazine and perfused transcardially with phosphate-buffered saline (PBS) followed by 4% paraformaldehyde in PBS. Brains were removed, post-fixed in 4% paraformaldehyde at 4 °C for 24 h, rinsed in PBS, and kept in 30% sucrose in PBS at 4 °C until they sank. They were then frozen with dry ice and sectioned coronally at 100 or 150 µm on a Leica SM2010 microtome, with every section collected. Sections were mounted on glass slides in DAPI Fluoromount-G, which stained nuclei with DAPI.

### Hardware

#### Choice of platform

We built FathomScan on a Zaber Nucleus microscope because its stage, focus axis, filter turret, LED illuminator, and laser autofocus are separate modules controlled through Zaber Motion Library, an open-source library (MIT license), with no closed acquisition software between the program and the hardware, such that focus moves, stage moves, and lamp switching can be timed and overlapped as the controller needs (Acquisition). The same microscope can also be run by Micro-Manager, through its Zaber device adapters, and by Zaber Launcher’s Multi-D Acquisition module, which allowed FathomScan to be compared with both on identical hardware (Comparisons). The camera is a standard USB3 machine-vision camera (Teledyne FLIR) driven through the vendor’s Spinnaker software development kit, and the computer an off-the-shelf mini PC. FathomScan keeps the stage, illumination, and camera behind a small hardware layer, such that other devices can be added without changing its focus control or reconstruction.

The Zaber Nucleus microscope (MKR025D core) comprised an X-ADR130B100B motorized XY stage, an X-LDA025A focus axis, an X-FCR06C-S filter turret with a full-multiband filter set for DAPI, FITC, and Texas Red (Semrock BrightLine LED-DA/FI/TX-A), a three-channel reflected-light LED illuminator (MLR3A-T13A; 385, 473 and 568 nm) driven by an X-LCA4 controller, and an HL04 laser autofocus sensor on an MJB25C-F1 junction block with a 785-nm notch filter. The objective was a Nikon CFI Plan Apochromat λ 4× (NA 0.20) or, for the 10× data, a Nikon CFI Plan Apochromat λ 10× (NA 0.45; 0.678 µm per binned pixel, field 1.39 × 1.02 mm), with a Nikon 200-mm tube lens. The camera was a Teledyne FLIR Blackfly S USB3 monochrome camera (BFS-U3-123S6M-C; 4,096 × 3,000 pixels of 3.45 µm, 0 dB gain, gamma off, 12-bit ADC, so that pixel values are linear in light), binned 2 × 2 (1.69 µm per pixel; field 3.46 × 2.53 mm). The control computer was a mini PC (AMD Ryzen 5 5500U, 6 cores, 16 GB, Windows 11).

### Software

FathomScan (Python 3.10; PySide6, Zaber Motion Library, PySpin, NumPy^56^, SciPy^57^, tifffile and Numba^58^) is released under GPL-3.0 with a user manual and hardware-free test programs. DEPTH is described below. The code version behind each dataset is recorded with the data (Data availability). Acquisition, registration and the stitched-image writer run as threads in one process. Waits shorter than the Windows scheduler tick use high-resolution waitable timers.

### Tissue survey

With an objective of 5× or lower (4× here), the areas to scan are set by a survey of the slide holder. If no focus has been found with the fitted objective in the session, the program’s autofocus (an image sweep, with the laser sensor where one is connected) runs first, at the stage’s position if that lies over a slide to be searched and otherwise at the middle of the first slide. The survey itself does not move the focus and does not use the laser. The stage glides along the long axis of each slide’s search area in strips without stopping while the camera runs free in the focus channel (385 nm) at 4 × 4 binning (about 57 frames per second). Each frame is placed by its camera timestamp against the stage positions read along the strip. The exposure is shortened so that the image smears by no more than 40 µm at the speed of the glide (0.3 ms at 130 mm/s), and successive frames along a strip overlap by at least 10% of a field. The survey takes its own dark frame, and the frames are reduced to a map of 40-µm pixels. Tissue is separated from glass by one brightness level learned from the histogram of the survey’s frames (at most 300 frames), which must lie at least 0.25 log units above the glass. A slide whose own level exceeds 1.3 times the common level receives its own. The frosted label end, the coverslip’s rims and the glow beside them, specks and debris near the coverslip’s edge, thin fibers and scratches, a lone curled fragment far from any section, and haze of mounting medium are then removed by shape and position, and the pieces of a torn section within 300 µm of each other are kept as one. A doubtful fragment is kept. Each slide receives one rectangle around all of its tissue with a margin of 200 µm, cut back at the label end, and these rectangles are the regions that acquisition tiles. The scan starts from the height that the autofocus found. In the run of Fig. 1b the areas were set 29.7 s after the click, the autofocus included. A region can instead be marked by two of its corners.

### Acquisition

FathomScan tiles each region so that neighboring fields overlap by at least a set fraction of the calibrated field (5% by default) and visits the fields in a serpentine order. At each field it moves the stage, sets focus, and images each channel in turn with that channel’s LED lit only during its own exposure. The next field’s move and predicted focus height are issued during the last readout. Every image is saved with its stage position, channel, and focus decision. Without focusing, a 4× field took 0.32 s, made up of stage travel, a 50-ms settling dwell, and three exposures with their readouts. Exposures were 4, 10, and 20 ms (385, 473, and 568 nm) at 2 × 2 binning (*Fast*); *Full detail* (no binning) and *Sensitive* (binned, full exposures) scale these four-fold.

### Focus

FathomScan predicts the focus height of each field from the heights already measured at neighboring fields, measures how well its recent predictions held, and spends focus frames on a field only to the extent that the prediction is uncertain. *Score.* A frame is divided into 8 × 8 blocks. Blocks whose standard deviation relative to their mean rises above the shot-noise floor of glass form the specimen mask. The score is the squared central-difference gradient averaged over the masked blocks, divided by the square of those blocks’ mean brightness. The mask is fixed once per sweep, on its sharpest-looking frame, so that every height is judged on the same pixels, and a block holding more than 40% of that frame’s masked energy is left out. The peak is refined by parabolic interpolation through the best sample and its two neighbors. *Sweeps.* A full sweep covers 120 µm in 5 steps. A verify sweep starts at the predicted height with 15-µm steps and extends one step at a time in the direction of rising sharpness (3–5 frames). Focus frames are 2 × 2-binned, 15-ms exposures of the 385-nm channel, with the lamp pulsed within each exposure. *Prediction-error control.* A field’s height is predicted from the heights measured at the nearest neighboring fields (a local plane through up to four within 12 mm). Fields with no measured neighbor are learned with a full sweep. Otherwise, a verify sweep starts at the prediction, its width set by the prediction errors, as twice the larger of the neighbors’ local spread about the prediction and the 90th percentile of the last eight errors (assumed twice the tolerance until two are known), plus four times the tolerance, between 60 µm and the full sweep. A window of 80% of the full sweep or more becomes a full sweep.

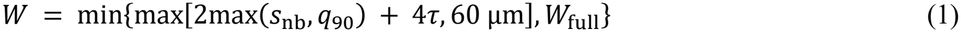

where *s*_nb_ is the neighbors’ spread about the prediction, *q*_90_ the 90th percentile of the last eight absolute prediction errors (2 *τ* until two are known), *τ* = 4 µm the trust tolerance and *W*_full_ = 120 µm.

A field is trusted after three consecutive verifications within the tolerance (4 µm) of their predictions and imaged at the prediction without a sweep. Trust is audited by a verify sweep, at first after every trusted field, and after one more trusted field for each audit that passes, up to four. A miss beyond the tolerance withdraws trust. After trust has once been earned, a single isolated miss is requalified by one agreeing verification, a second by three. A sweep whose peak lies at its edge, or that sees no peak, escalates to a full sweep and requires the full three agreements again. A weak verify peak (peak-to-baseline ratio below 1.5) neither builds nor breaks trust, and a field with nothing to focus on leaves the controller unchanged. *Starting focus.* The first field is found with a full sweep, repeated at the grid’s middle field if it finds no peak, or from the laser autofocus’s lock when the laser is on. A sweep whose peak lies at its window’s edge is repeated, centered on that edge. *Depth of field.* The depth of field was taken as λ/NA² + e/(M·NA), which with λ = 0.46 µm, NA = 0.20, a binned pixel e = 6.9 µm, and a measured magnification M = 4.08 gives 20 µm, or ±10 µm.

### Calibration

Each objective is calibrated once, for pixel size and camera angle from the seams of a scan, for the illumination profile of each channel from a uniform fluorescent slide, and for a dark frame. *Geometry.* For each adjacent pair of fields of a finished scan, the integer offset comes from zero-padded (non-circular) cross-correlation of high-pass-filtered, 4×-reduced copies, which is robust to large calibration errors and to either axis direction. It is refined at full resolution on the high-passed overlap strips, where phase correlation^59^ locates the integer peak and a quadratic surface is fitted to the normalized cross-correlation at the 5 × 5 integer shifts around it (pairs with a peak correlation below 0.3 are not used). Each pair gives a pixel size (stage step over the length of the image displacement) and an angle (from the displacement transverse to the step). Per axis, the calibration is the median over pairs, after discarding pairs more than four median absolute deviations away, reported with its standard error. The camera angle is the mean of the X- and Y-pair angles, which differ by the non-orthogonality of the stage axes. Check geometry offers the result when it differs from the calibration in force by more than three standard errors and by more than 0.01% in pitch or 0.005° in angle. *Illumination.* With a fluorescent slide (here a fluorescent reference slide) under the objective, the laser off, and focus moved away from the slide by 150 µm of blur at the objective’s NA (735 µm at 4×; so that the slide’s own texture is averaged out), each channel’s exposure is set to 35% of full scale and the slide imaged at 25 scattered offsets 0.6 fields apart. The log profile is solved jointly with a smooth (quadratic) model of the slide’s brightness, which fixes the profile’s shape but not its linear tilt, since a sloped slide and a tilted profile produce the same images. The tilt comes from pairs of views half a field apart in X and in Y over the same patch of slide (A-B-B-A, four centers). In their overlap the slide cancels and the ratio of the two views is the profile’s tilt, applied only if that ratio is flat across the overlap (within 3%) and at least two standard errors from zero. A frame with all LEDs off follows every lit frame and is subtracted from it, because the slide phosphoresces after illumination at 568 nm. References are stored at full resolution and interpolated linearly between cell centers when applied. A reference measured on a uniform slide is not refined from scans. Without a uniform slide, the specimen is imaged at 16 known stage offsets and the profile solved as the factor that makes those observations agree. *Seam brightness.* The brightness step at a seam is, for each overlap, the mean log ratio of the two fields’ views of the same tissue, measured over two scans not used for calibration. *Dark reference.* Frames taken with all LEDs off, for each gain, are subtracted before illumination correction.

### Online reconstruction

FathomScan registers each seam as soon as both of its fields are saved, solves the fields’ positions from the seams, and writes the corrected, stitched image band by band while the scan continues. *Seams.* As each field is saved, a seam-scout thread registers its overlap with every field already imaged beside it (X and Y seams alike) on the raw frames. The overlap strip of each frame is cut at the nominal step (the calibrated lattice turned back by the camera angle) and high-pass filtered (subtracting a Gaussian blur of 8 pixels s.d.). The whole-pixel shift is found by windowed phase correlation^59^, and the sub-pixel shift by fitting a quadratic surface to the normalized cross-correlation at the 3 × 3 whole-pixel shifts around it. The fit is repeated with the second strip resampled (cubic spline) by the shift found so far, until the correction falls below 0.01 pixel (at most five fits), because a quadratic fitted across a correlation peak leans toward the nearest whole pixel by up to a tenth of a pixel, and is unbiased once centered on the peak. Seams whose peak normalized cross-correlation is below 0.3 (glass, blank edges) are not used. The same thread then measures knots along each seam (windows of ≥192 pixels) for the warp that bends the blend band, X seams first, whenever no new field is waiting. At the end of a scan the last seams are registered and their knots left out. *Placement.* The seams’ shifts, turned into the stitched image’s frame by the camera angle, are solved for one offset per field in weighted least squares (weights, the correlation peaks), with a pull of every field toward its calibrated lattice position at 10⁻³ of the median weight, which fixes the free translation and leaves fields without a usable seam at the lattice.

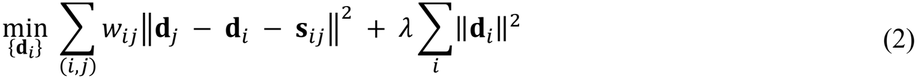

where *d_i_* is field *i*’s offset from its lattice position, *s_ij_* the shift measured across seam (*i*, *j*) minus the lattice step, *w_ij_* its peak normalized cross-correlation and *λ* = 10⁻³ median(*w*).

The seam that disagrees most with the solution is dropped and the solution repeated, one seam at a time, until every remaining seam is within the median plus three robust standard deviations of the first solution’s residuals, or 0.5 µm, whichever is larger. Offsets are bounded at 10 µm. *Streaming.* The stitched image of each channel is written as a 16-bit BigTIFF during the scan, band by band (512 rows), in the order in which the scan completes them. A band is written once every field that can reach it has been imaged and the seam scout has measured their seams, and once the row after its last row is complete. The seams measured so far are then solved with the fields already written held fixed, and the band’s fields are frozen at their offsets. Each field is drawn at its offset, corrected for dark and illumination, turned by the camera angle, and blended with ramps across its overlaps. Within the blend band the warp applies only the knots’ variation along the seam (their median, the knots’ own reading of the seam’s shift, is removed, since the placement has already taken the shift up from the whole overlap). Each band is written to the file as soon as it is drawn, with positioned writes that let acquisition continue meanwhile and keep nothing of the image in memory. A run stitched after the scan is placed by the same solve, without freezing. Offsets are written to registered_offsets.json. The live mosaic on screen is registered separately, field by field against the neighbors already placed.

### Ground-truth assays

#### Focus

At every field, frames at 385 nm (5 ms, 2 × 2 binned, laser off) were taken from 40 µm below to 40 µm above the median height of the runs being scored, in 2-µm steps. Each plane was scored by the Brenner gradient^60^ (mean squared difference of pixels two apart on 2 × 2-averaged pixels, divided by the squared mean), and in the saved stacks also by normalized variance, Tenengrad (squared Sobel gradient), and Laplacian energy, each normalized by brightness^17–19^. Each measure’s best plane is the peak of a Gaussian through its best sample and its two neighbors, and the ground truth is the median of the four (Brenner alone where only Brenner was recorded). Twelve fields were stacked again after each ground truth to measure drift and repeatability. *Seams.* After a scan, without moving the slide, one frame was taken centered on each seam at the mean of the two fields’ focus heights, and six at field centers as controls. The part of the frame in each field was registered against that field (phase correlation refined by the normalized cross-correlation fit above, on high-passed images). The difference of the two offsets is the true offset between the fields. The stage error is the calibrated stage step minus the true offset, an offline stitcher’s is its registered layout minus the true offset, and a stitched image’s is read by registering the two sides of the frame, clear of every overlap and turned as the renderer turns fields, against the stitched image. Seams with too little texture on either side (normalized cross-correlation below 0.5) were not scored. Frames are taken within minutes of the scan they score. A placement solved from the seams is also scored from its layout, as the lattice step plus the difference of the two fields’ offsets, against the true offset turned into the stitched image’s frame. For the VS120, whose tile layout is not recorded, seam placement was scored against its own z-stacks (Commercial scanner).

### Replay of focus strategies

FathomScan’s focus code (sweep functions and the tier state machine) was run unchanged against saved z-stacks of all 108 fields (±51 µm in 3-µm steps, 385 nm at 15 ms), visiting the fields in the order of a scan, with a simulated stage that records the height requested and a camera that returns the saved frame nearest to it. The acquisition’s escalation and clamping rules were reproduced. Focus maps of k × k points were simulated by full sweeps at evenly spaced fields and linear interpolation (nearest value outside their hull). Focus time per field was modeled as 73 ms per sweep frame plus 30 ms per sweep, and 0.13 s of travel per focus-map point. The modeled times were shorter than those measured on the instrument and are therefore comparable between strategies rather than absolute. Full sweeps in the replay are limited to the saved ±51 µm rather than ±60 µm.

### Surface statistics

These analyses describe how the in-focus height varies across a slide and how accurately it can be predicted, which determines the focusing effort that a field requires. *Slides and heights (Fig. 5a,b).* Four whole slides of mouse brain sections (those also imaged on the commercial scanner, Fig. 5j–m) were each scanned whole by FathomScan at 10×/0.45. A field’s height is the in-focus height FathomScan itself measured there (385 nm) from its focus sweep, learned or verified. Fields the scan called empty were left out, and so were fields with tissue on less than 5% of their footprint, because fields of bare glass focus higher. These heights agree with 1-µm z-stacks of the same fields within a median 0.9 µm. Fig. 5a shows the second slide, heights relative to the slide’s median. *Height difference against distance (Fig. 5b).* For every pair of measured fields on a slide, the absolute height difference was taken against the center-to-center distance, and the pairs binned by distance (13 edges spaced about evenly in logarithm from 0.6 to 48 mm; bins of at least 10 pairs, plotted at their mean distance). The black line is the median per bin for the slide of Fig. 5a, with its 10th–90th percentiles, and the gray lines are the medians of the other three slides and of the 4× slide described below. No curve was fitted. *Neighbor prediction (Fig. 5b, diamonds).* At each objective, the error of predicting a field’s height as the mean of its already-scanned 8-neighbors (serpentine order) was computed against z-stack truths and plotted at that objective’s field step: 4×, 2.37 mm, median absolute error 3.6 µm (131 fields of one slide; truths the consensus of three ±40-µm stacks in 2-µm steps); 10×, 0.93 mm, 3.4 µm (157 fields of three sections; 1-µm stacks); 20×, 0.41 mm, 2.0 µm (41 fields; 0.5-µm stacks, the neighbors being those with a truth). At 10×, 29% of neighbor predictions (95% CI 22–36%) fell within the depth of field. *The 4× surface.* For the strategies below, the in-focus surface of the 4× whole slide was taken from the three z-stack ground truths recorded around the head-to-head runs (168 fields; ±40 µm in 2-µm steps; 385 nm, 5 ms; Brenner measure). A field entered if its peak lay inside the stack, its contrast (peak over baseline) was at least 1.2 in all three, and it held tissue (≥5% of its footprint; 132 fields). Each truth’s common offset (the median difference from the first) was removed and the three averaged. *Strategies.* Every strategy predicts each tissue field without using that field. They were one height (the central field’s), the best plane and quadric (fitted to all fields, an oracle no scanner has), focus maps of n × n evenly spaced fields with linear interpolation between them (nearest value outside their hull; the map points themselves excluded from scoring), the mean of the already-scanned 8-neighbors in serpentine order, and a plane through the already-scanned fields within 1.5 steps. Fractions within the depth of field carry 95% bootstrap CIs over fields (4,000 resamples). *Scaling.* The depth of field of each objective is λ/NA² + e/(M·NA) (Methods, Focus), that is ±10 µm at 4×/0.20, and, for the 10×/0.45 and 20×/0.75 objectives (both used here), ±1.9 and ±0.66 µm. Field steps scale inversely with magnification (nominal steps of 2.37, 0.95, and 0.47 mm; the scans used for the z-stack truths stepped 0.93 and 0.41 mm at 10× and 20×). *Within fields*, each of the 108 fields of the saved 15-ms stacks (±51 µm in 3 µm) was cut into 16 × 12 blocks (0.22 × 0.21 mm). Each block’s Brenner score (pixels two apart on 2 × 2-averaged pixels, over the squared mean) was computed at every plane and its peak refined by a parabola. Blocks whose score varied at least 2.5-fold through the stack and peaked inside it were kept. Heights relative to each field’s median block, minus the median pattern over fields (field curvature and tilt of the optics), gave the semivariance between blocks within fields at 0.2–3.2 mm, which is an upper bound, as a block’s sharpest plane also follows the depth of its content and carries its own noise. Frames per field are the 120-µm search range, or ±3 s.d. of the prediction, divided by the depth of field.

### Focus effort

Per run of the head-to-head (FathomScan default, seven whole-slide scans; verify every field, two; full sweep every field, two), the frames each field spent focusing were read from its record (verify sweeps report their frames; a full sweep is the configured five frames over 120 µm; an escalation adds one full sweep; a trusted field takes none), and averaged over all 168 fields. Fields in focus are the tissue fields within ±10 µm of the interpolated ground truths. A focus map of n × n points was charged n² full sweeps over the slide, and its accuracy was taken as that of interpolating the ground truth itself at the map points, an upper bound for any real map, which carries its own sweep errors.

### Ablation of the focus controller

The replay above was run with FathomScan’s current code and default (trust tolerance 4 µm, an audit after every trusted field) and with one part of the controller removed at a time: the trust tier (every field verified); audits (trusted fields never re-measured); the spatial prediction (every sweep centered on the previous field’s height, and trust imaging at that height); the plane model (inverse-distance mean of the nearest measured fields only); escalation of a verify whose peak lies at its edge or that does not move to a full sweep; and the clamp of weak verify peaks. Frames were read from disk on demand. Changes in in-focus verdicts against the full controller over the 108 fields were tested with the exact McNemar test.

### Offline stitchers

All four were given the raw 385-nm tiles of the whole-slide scan scored in Fig. 5h (168 fields), FathomScan’s stage-lattice layout as their starting positions (the calibrated lattice, in pixels) and 1.69 µm per pixel, and were run on the instrument’s computer after acquisition. Each registered layout was scored on the same 285 seam-straddling frames as FathomScan’s placement (layout step minus true offset, both in the raw frame). *Fiji* Grid/Collection stitching 2.18.0 was run with positions from file, sub-pixel accuracy, a regression threshold of 0.30, and displacement thresholds of 2.5 and 3.5. Its time is that of registering and fusing three channels inside Fiji (236 s, start-up excluded), measured on the same slide. *ASHLAR* 1.20 was run through its Python API, with a reader serving the tiles at the layout’s positions and EdgeAligner defaults (maximum shift 15 µm, α = 0.01, no filtering). Registration took 67 s, and merging and writing three channels as a pyramidal OME-TIFF a further 297 s. *MIST* (Fiji plugin) was run headless with a row–column file pattern from the lower left, the Java FFT, and overlaps and stage repeatability estimated by MIST. Its global positions are reported in whole pixels. Registration with fusion of 385 nm took 53 s, and assembling 473 and 568 nm from its positions took 50 and 51 s (each run including Fiji start-up). *BigStitcher* 3.0.8 was run headless on a dataset written directly as SpimData XML, with phase correlation at full resolution, links kept with r ≥ 0.7 and a total shift ≤ 20 pixels, and two-round global optimization with relative and absolute thresholds of 2.5 and 3.5 pixels. Registration took 64 s, and fusion was not run.

### Flat-field correction

BaSiC (basicpy, default parameters; flat field only, with FathomScan’s dark frame subtracted first; flat and dark fields together; and flat field with its smoothness autotuned by basicpy) was fitted on each scan’s own 108 tiles per channel (two scans used for none of FathomScan’s references). Every correction was scored identically. For each column and row seam, the median log ratio of the two fields’ dark-subtracted, corrected views of the same tissue in the overlap was taken (pixels above the 40th percentile in both), and the score is the r.m.s. over column and row seams together, averaged over the two scans. CIDRE^33^ (the ImageJ plugin of its repository, compiled from its source and run with its defaults, including automatic regularization; one line changed, so that values its bicubic reduction leaves below zero enter the first bin of its entropy histogram instead of stopping the plugin) was fitted on the same tiles, as scanned and with FathomScan’s dark frame subtracted first. Tiles were corrected as the plugin corrects them, (I − z)/v, and scored likewise.

### Comparisons

*Acquisition software supplied for the microscope.* The comparison used Micro-Manager 2.0.3 with Zaber’s device adapters through Pycro-Manager 1.0.2 and Zaber Launcher 2026.7.29-1 Multi-D Acquisition, both focusing with the microscope’s laser autofocus referenced on a reflection and offset to the tissue, with Fiji 2.18.0 Grid/Collection stitching of their tiles. For Fig. 5h, Fiji registered FathomScan’s own fields with the same thresholds and fusion off. *Whole slide.* All routes imaged the same slide at the same 168 stage positions (FathomScan’s grid of the scannable area). FathomScan ran at its defaults in seven whole-slide scans (five, then two interleaved with two scans each of its other two focus modes, verify every field and full sweep every field), with seam registration as above on one further scan. Launcher used presets per channel (lamp at 100%, filter 1, camera trigger pulse equal to the exposure, focus offset after each autofocus, entered in µm) and autofocus from a reference position at every field. The camera recorded each trigger and Launcher’s device log gave each frame’s position and height. In Micro-Manager, a Pycro-Manager hook moved focus to the reference height, ran the autofocus, and moved to lock plus offset before the first channel of each position, with the channel presets applied through the event’s configuration group. The ground truth was z-stacks (±40 µm, 2 µm, 385 nm, 5 ms) at all 168 fields before, between, and after the runs. Each run was scored against the truths interpolated to its middle. Fields with tissue had at least 5% of the footprint brighter than twice the glass level at both 473 and 568 nm (132 fields). Flatness was computed as the ratio of each route’s image to FathomScan’s at the same stage points (the specimen cancels) in 16 × 12 blocks per field, normalized to the field’s center and taken as the median over fields with tissue, multiplied by FathomScan’s own pattern from two of its scans on different grids.

### Commercial scanner

An Olympus VS120 (UPLSAPO 10×/0.40, Olympus XM10 camera at 0.644 µm per pixel, X-Cite exacte lamp, VS-ASW FL 2.7) and FathomScan (Nikon 10×/0.45) imaged the same four slides of one brain (the 47-section series of Whole-brain series) at 10× (the VS120 has no 4× objective, its next lens being a 2× for overviews) in the same three channels, each channel at the same exposure on both instruments (3, 10, and 20 ms at 385, 473, and 568 nm), so that differences in time and quality come from focusing, stage motion, stitching, and correction rather than exposure. The instruments’ cameras and light sources differ, and image brightness and noise were therefore not compared. The VS120 ran its standard fully automatic fluorescence workflow (label and overview images, tissue detection, a focus map in its automatic mode on the 385-nm channel, scan) once per slide, operated by the core facility. Immediately before the scans, its flat-field correction was calibrated on a uniform slide with the software’s calibration function. Its time is the scanning time that its software records for each slide, from the label image to the end of the scan, the overview and the focus map included. FathomScan’s time runs from Start to the stitched files (Whole-brain series).

### Focus

Three sections per slide (those nearest each end of the slide’s long axis and the one nearest the middle) were z-stacked on the VS120 after its scans, in 25 planes at 1-µm steps about its own focus map (±12 µm, three channels), with the slide reloaded. On one slide the same section was stacked twice, leaving 11 sections. Because heights cannot be compared across a reload, each scan was scored by the sharpness that it kept. In blocks of 0.49 mm on each stack’s grid, located in the scan to the pixel, the Brenner measure (as in Ground-truth assays) of the scan’s 385-nm image was taken as a share of the highest in the same block’s z-stack, both at the half-resolution level of the VS120’s image pyramid (1.29 µm per pixel). Blocks with tissue over at least half their area, whose stack changed its Brenner measure at least 1.2-fold through focus, were scored (844 blocks). In 28% of them the sharpest plane lay at an end of the stack, where the true best is sharper still, so the share overstates the VS120’s sharpness. A block’s defocus was taken as the distance from the stack’s sharpest plane to the nearest height at which the stack’s Brenner curve falls to the scan’s value and is reported only where the stack brackets focus (608 blocks), against the VS120’s depth of field (λ/NA² + e/(M·NA), ±2.2 µm). FathomScan’s share and errors are those of its own scans of the same slides against its ±25-µm z-stacks of three sections per slide (516 fields; depth of field ±1.9 µm). The VS120’s focus map was also scored as FathomScan’s scan was (Extended Data Fig. 9e). After each slide was reloaded for the z-stacks, the scanner made a new focus map (automatic mode, 385-nm channel), and each stack was centered on the height that this map set for its field. The focus map’s error is therefore the stack’s center minus the in-focus height found by the ground truth. The operator refocused a field with the software’s semi-automatic focus only where it was clearly out of focus. This manual correction favors the VS120 in the comparison, because it can only have reduced the VS120’s errors. Even so, FathomScan’s scan was far closer to focus than the VS120’s focus map (median errors 0.9 against 11 µm). The truth was taken as for FathomScan (the consensus of four focus measures, Brenner contrast of at least 1.5, at least three measures within 6 µm) in the same 0.49-mm blocks, and a block whose Brenner peak lay at a stack end was counted as beyond 12 µm, as were FathomScan’s errors beyond 12 µm (283 blocks, 131 beyond).

### Seams

The VS120 records no tile layout, so its seams were located from the faint brightness pattern that its tiles leave on the glass (period and phase per axis, 0.81 mm by 0.59 mm). On one slide this pattern was too faint across rows, and the row seams located from the brightness step on tissue did not differ from the control, so that slide’s row seams were left out. The brightness step at a seam is the mean log ratio of the delivered image in strips 4 pixels wide on either side of it, over tissue, per channel. The same measure at lines midway between seams, where there is no seam, gives its floor. Because the VS120 delivers only the stitched image, this is not the overlap measure of Fig. 5i. The same measure was run on FathomScan’s stitched images of the same slides, binned to the same pixel size, at the midlines of its overlaps, taken from its tile layout, and at lines midway between them. FathomScan blends its tiles across each overlap, so a difference in brightness between two tiles is spread over the overlap rather than stepped at a line. Fig. 5i measures that difference itself. Seam placement was scored against the z-stacks, which were acquired on their own tile grid after the reload. The image on each side of a seam was located in the stack’s sharpest plane (normalized cross-correlation, sub-pixel peak), and the difference between the two offsets is the seam’s placement error. The same measure at midway lines gives the method’s floor. Only the three stacks whose floor was at most 1.2 µm were used (237 seams), the others being too blurred to locate the images. Field flatness was not compared, as no uniform slide was imaged on the VS120. The two instruments’ fields, and seams against midway lines, do not pair, and were compared with the two-sided Mann–Whitney U test.

### 10× objective

The 10× data were acquired on the same microscope and slide, with the 4× objective replaced by the 10×, the laser autofocus off, and focus starting where the operator had focused. *Calibration.* Pixel scale and camera angle were measured from every seam of a first scan. For illumination, the profiles were measured on defocused white paper (FathomScan’s uniform-slide routine, 25 positions and 8 half-frame pairs), with the 385-nm left–right tilt taken from shifted views of tissue. Checked on the tissue the scans share, mean brightness steps at seams were within 3% in every channel and direction, against up to 16% uncorrected. *Focus sampling.* FathomScan scales the sampling inside the unchanged 120-µm search by k = 4/M above 5×, giving a verify step of 10k µm (4 µm) with up to ⌈28/step⌉ extensions (7), the verify flatness gate 1 + 0.06(step/15)² (floored at 1.01), the trust tolerance × min(1, 1.25k), full-sweep planes 25k µm apart (13 planes), the empty-field test on frames averaged n × n with n = round(0.8/k) (2), and no trusted fields. *Ground truth.* At every field, after each scan, a z-stack of ±35 µm in 1-µm steps (385 nm, 15 ms, binned) was scored by the Brenner gradient and by FathomScan’s own measure. A field’s in-focus height is the mean of their two peaks (log-parabola vertex). Fields with the peak on the stack’s edge or a Brenner contrast < 1.5 were excluded. Three truths of one section agreed to 0.57 µm (s.d. per field). A field was counted as in focus within ±1.9 µm of the truth. A 100-µm section’s sharpness stays near its maximum over several micrometers, and the worst fields had broad plateaus or a second, deeper peak (a fold), each missed equally in every scan. The sharpness reached is therefore reported alongside the error. *Sharpness reached* is each measure at the imaged height, interpolated in the field’s own stack, divided by its maximum. *Seams.* At every seam a frame was taken at each field’s own imaged height (same stage position), and each half of the seam was registered from the frame at its own field’s height. The images were band-passed (Gaussian 1.5 px low-pass, 25 px high-pass) before matching because the 385-nm frames at 10× are noise-limited. Focus moves shift the image sideways by a fraction of a pixel (control frames), a floor for this assay. Placement scored from the solved field offsets was within 0.60 µm at 10× (94 seams; the calibrated lattice 0.64 µm) and 0.86 µm at 20× (71 seams; 1.12 µm), close to the assay’s own floor. *Timing.* Timing used 12 scans of 1 to 55 fields centered on one section, scans of two further single sections, three scans of two to four sections, and one scan of the nine reachable sections (18 scans). *Replay.* One section was scanned and then a z-stack taken at every field with every frame kept (±35 µm in 1 µm, 15 ms, binned, the focus frames’ own exposure), and FathomScan’s focus code was run against it as in the 4× replay, with the 10× settings. *Reach.* The objective’s working distance does not clear the slide holder at one end of the slide. The three sections there were therefore not imaged. *Whole slides.* The four slides of the 47-section series were scanned whole at 10× (all their sections and a 0.8-mm margin; 552–900 fields, 6.9–11.4 cm²; 3, 10, and 20 ms at full light, focus frames 3 ms), each from the height the operator had focused at, in 5 min 41 s to 9 min 20 s. On these slides the 10× profiles above left brightness steps across X at seams (a left–right tilt they lacked). A linear tilt per channel, exp(a_x x + a_y y) across the field, fitted to the overlaps of one whole-slide scan and checked on another slide’s, removed them, and the profiles were corrected by it before the scans reported here. Three sections per slide (those nearest each end of the slide’s long axis and the one nearest the middle) were z-stacked at every field after the slide’s scan, without moving the slide (385 nm, 3 ms, ±25 µm in 1-µm steps, approached from below; 530 fields), each section found on the slide by registering its 4× overview to the 10× scan. The truth was obtained as in Ground-truth assays (the consensus of four measures; fields with Brenner contrast < 1.5 or no three measures agreeing within 6 µm excluded; 516 scored).

### 20× objective

The 20× data were acquired on the same microscope and slide with a Nikon CFI Plan Apochromat λ 20×/0.75 objective (working distance 1.0 mm), with the laser autofocus off. *Calibration.* Pixel scale and camera angle were measured from every seam of a 42-field scan of one section. *Illumination.* The profiles were measured on a defocused white target, with the left–right profile from shifted views of one section, and refined by a low-order correction fitted to the tissue seams of two scans of one section. On a held-out scan of another section, mean seam steps were within 0.6% in every channel and direction, against up to 6.9% uncorrected. *Ground truth.* Z-stacks of ±25 µm in 0.5-µm steps (385 nm, 3 ms, binned) were taken on a checkerboard of each section’s fields after its scans and scored as at 10×. Two truths of the same 42 fields 45 min apart agreed to 0.37 µm (robust s.d. per truth). A field was counted as in focus within ±0.66 µm of the truth. The 4× and 10× scans ran with a rule, since removed, that held weak verify peaks (under 1.5-fold) within 6 µm of the prediction. The 20× scans ran without it. *Timing.* Timing used scans of 1 to 30 fields at the center of one section (two scans each), of three single sections, of two to four sections, and of the nine sections of the 10× scan in one 20× scan, all with the released code. The seam, surface, and replay measurements come from scans a day earlier with an earlier version of the code, which changes no image.

### DEPTH-section

DEPTH (Python, NumPy, SciPy, scikit-image, and ONNX Runtime; GPL-3.0, network weights under the DINOv3 License) places coronal mouse brain sections in the Allen CCFv3^4^ with two networks, DEPTH-section, described here, and DEPTH-slide (below), in the software the section network and the slide model (`slide_seg`). DEPTH-section does not predict a cutting plane. For every part of the tissue it predicts the atlas coordinate of that part together with an uncertainty, and the plane of each piece of tissue is then computed from these coordinates by a robust fit. The network is trained mainly on synthetic sections that are cut from the atlas and damaged together with their labels, which gives it exact targets for damage that cannot be annotated on real sections.

### Network

A section image of any size and bit depth (bright-field images are inverted) is reduced to 25 µm per pixel and centered, by its tissue, on a 512 × 512 canvas. The network is a ConvNeXt-Tiny encoder^45^, initialized from Meta’s DINOv3 weights^61^, with a feature-pyramid decoder to stride 4. For every 100-µm cell of the canvas (4 × 4 pixels of 25 µm, the decoder’s output grid) it outputs the CCFv3 coordinate (µm) of the tissue there, the scale *b* of a Laplace distribution of its error, and a tissue logit. A second head gives a tissue mask at the canvas’s own resolution, and a third which side of the midline the tissue resembles.

In detail, the four encoder stages (strides 4 to 32; 96 to 768 channels) each pass through a 1 × 1 convolution to 128 channels. A global context vector (a linear map of the mean-pooled deepest features) is added to the deepest level, and the levels are merged top-down by bilinear upsampling, summation, and a block of 3 × 3 convolution, group normalization, and GELU. Two further blocks and a zero-initialized 1 × 1 convolution give five outputs per 100-µm cell (128 × 128 cells), namely the coordinate, parameterized as ŷ = (6,600, 4,000, 5,700) µm + 5,000 µm × output, the log-scale ℓ, with *b* = exp(ℓ + 4) µm, and the tissue logit. The side head is one such block and a 1 × 1 convolution on the same features. The mask head maps them to 32 channels, upsamples them to 50 µm per pixel, concatenates the image, and applies three 3 × 3 convolutions (16 channels) before upsampling to 25 µm.

### Training

The loss for a batch is the negative log-likelihood of the Euclidean coordinate error under an exponential distribution with scale *b_c_* (the Laplace form applied to the three-dimensional distance) plus a binary cross-entropy for the tissue fraction,

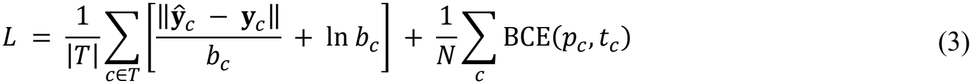

where *T* is the set of labeled cells of the batch (cells at least 25% tissue, labeled with the mean CCF point of their tissue pixels, and wholly inside the label after augmentation), *N* all cells of the batch, *y_c_* the target in µm, *t_c_* ∈ [0, 1] the cell’s tissue fraction, *p_c_* its predicted tissue probability and *b_c_* = exp(min(max(ℓ*c* + 4, 1), 9)) µm. Targets are expressed face up (seen from the anterior face, as in QuickNII^35^), also for mirrored sections and pieces (the ML coordinate reflected about the midline). Whether a section really lies face down is decided from its neighbors (below).

Training used a batch size of 24, AdamW (weight decay 0.05; learning rate 1.5 × 10⁻⁴ for the encoder and 3 × 10⁻⁴ for the decoder), 1,000 warm-up steps followed by cosine decay to zero at 60,000 steps (1.44 million samples), a gradient norm clipped at 2, bf16 mixed precision, and seed 0. The shipped weights are the average of the five checkpoints from 20,000 to 60,000 training steps (one every 10,000), a rule fixed on an earlier run before the test set was scored. The side head was then trained, on the frozen network and the same data, with the binary cross-entropy of the side of labeled cells more than 100 µm from the midline (10,000 steps, batch 24, learning rate 10⁻³, 300 warm-up steps, cosine decay). The mask head was trained with binary cross-entropy plus soft Dice on 56 hand-corrected outlines of our reference series (Whole-brain series) at 25 µm, each in its eight quarter-turn and mirror views (3,000 steps, batch 6, AdamW, learning rate 2 × 10⁻³, weight decay 0.01, cosine decay). Training took 2.5 h on one NVIDIA RTX 4090. For inference, matrix products are quantized to int8 in ONNX Runtime, with the same accuracy.

### Training data

The real data were the coronal Allen Mouse Brain Atlas images^1,2^, each at its plane in CCFv3 composed from Allen’s 2D and 3D alignments, with background removed by an Otsu threshold on log intensity, split by specimen (80% of specimens for training, 10% for validation, and 10% for testing; 17,072, 2,221, and 1,932 images). Sections with more than 25% of their labeled cells outside the brain were dropped as misregistered, leaving 14,845 training images (9,925 in situ hybridization, 4,920 connectivity; 192 specimens) and 2,006 validation images, and the specimen behind a ground-truth series was excluded.

The synthetic data were 42,000 sections (and 1,000 for validation) rendered from the Allen Nissl volume as DAPI-like 4× fluorescence and then damaged as sections are on a slide. Each synthetic pixel is traced to its CCF point, and its label is therefore exact. Planes were centered uniformly between AP 0.3 and 13 mm (between 0.3 and 3 mm in 40% of sections), with both cutting angles drawn from normal distributions of s.d. 4° (10° in 25% of sections) clipped at ±20°. The rendering applied a contrast curve, a bright cut rim and dim interior, blur, noise, our 3.53 × 2.59 mm tile vignetting, uneven illumination, specks, fibers, and bubbles. The damage comprised hemispheres apart (35% of sections), left and right olfactory bulbs apart (85% of sections containing bulb), the olfactory part (bulb and peduncle) detached from the cortex (75% of sections holding both), pieces turned, mirrored (40%), and moved apart without overlap, isolated single pieces, face-down sections (25%), smooth warps up to 250 µm plus a warp per piece, tears, holes, folds, open or torn ventricles, and fragments. The generator’s steps are drawn in Fig. 3a and those of the synthetic-slide generator (DEPTH-slide, below) in Extended Data Fig. 5d.

Training batches were 75% synthetic. Of the Allen draws, 30% came from in front of AP 3.5 mm and 15% from bulb-rich sections, and 70% were damaged online as the synthetic ones are (and in 40% of those, a band 50–175 µm wide inside the tissue’s edge was darkened ×0.35–0.8 or, in 40% of these, brightened ×1.3–2.0, as cut rims appear on our sections, with the labels unchanged). Augmentations were exact quarter turns and mirror (drawn once per batch), scale changes (log-uniform within ×/÷1.25, applied to half of the samples), shifts of up to ±1.6 mm, gamma, contrast, blur, noise, and contrast inversion (15%). Every random parameter and augmentation, with its distribution and probability, is in the generators’ and the training code (Code availability).

Training and checkpoint averaging used synthetic and Allen validation data only. DeepSlice’s test set was scored for candidate models before release and served, with our reference series, as one of the release checks. Its reported error is therefore not wholly independent of model choice.

#### From coordinates to placements

An affine map *A* from canvas positions *x_c_* to the predicted CCF coordinates is fitted with each cell weighted by its tissue probability over its scale, *w_c_* = *p_c_* / *b_c_* (*b_c_* clipped to e¹–e⁹ µm), and a Huber loss,

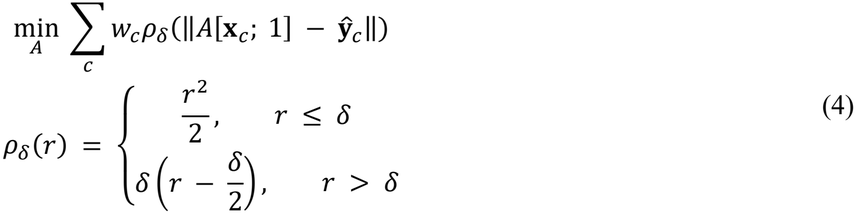

with *δ* = 150 µm, solved by six rounds of reweighted least squares (weights *w_c_* min(1, *δ*/*r_c_*)). Shear is then removed, the two in-plane axes being replaced by the nearest orthogonal pair (from the singular value decomposition of the 3 × 2 linear part), their lengths kept, about the weighted centroid of the cells. This gives QuickNII’s anchoring, the origin **o** and in-plane axes **u** and **v** that place image pixel (*x*, *y*) of a *W* × *H* image at

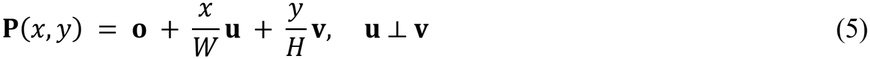

Tissue is split into connected pieces, each fitted on its own. Pieces that touch are cut apart where the network reads two placements, and a piece the network reads with low confidence is placed by matching its outline to the atlas, on the side the side head gives when it is confident, face down if need be. For each piece DEPTH reports its side, whether it is olfactory bulb or brain, and its completeness (area over the brain’s cross-section on its plane). When the pixel size is unknown, it is estimated from the tissue (three passes to a fixed point of the scale the fit implies).

### Series

With section numbers, all sections are given one pair of cutting angles, the Huber means (*δ* = 2°) of the sections’ own angles, and their positions are put on a robust smooth curve in section number (a straight line of known slope when the spacing is given). The AP position of section *i* is the local-linear estimate

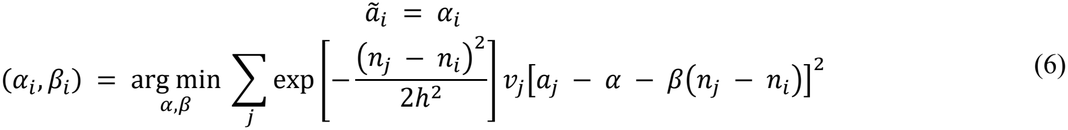

over the sections’ own AP readings *a_j_* and numbers *n_j_*, with a Gaussian kernel of ℎ = 10 sections and robust weights *v_j_* = min(1, 150 µm / |*a_j_* − ã*_j_*|), zero beyond 500 µm, updated over ten rounds from a Huber straight line. A section whose own reading lies more than 500 µm from the curve is flagged, and both placements are kept. Two adjacent numbers read as the two hemispheres of one section share a position, and a step of two spacings marks a missing section. Finally, each placement is adjusted until the atlas outline matches the tissue mask (outline fit). During a FathomScan scan each section is read by the network once, as its slide is written, and the series is placed later from the stored readings, which gives exactly what placing from images gives.

*Evaluation.* The protocol was fixed before any number was produced. For a section whose tissue pixels form the set *Ω*, the error is the median distance between the CCF points that the predicted and the reference anchorings give each pixel,

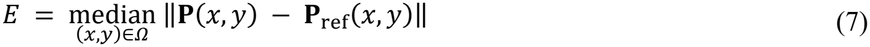

with **P** and **P**_ref_ the anchorings of equation (5). The median, mean, and 90th percentile over sections are reported. The test set was DeepSlice’s released ground truth^41,48^ (315 sections, 7 series), with pixel size estimated, since it is not given. The reference was the mean of its two experts’ anchorings. Because that mean contains each expert, an expert’s distance to it is exactly half the two experts’ disagreement. Fig. 3c therefore scores every route against each expert alone, a level of several operators as the mean of their distances, and the operators’ alignments were scored by the same code. Region groups follow the experts’ AP. Paired differences between methods are medians over sections with bootstrap 95% CIs (5,000 resamples).

The scores of Fig. 3c,d are those of DEPTH’s single-plane estimate, the plane DEPTH gives each section before the pieces are fitted on their own and the atlas is bent to the tissue. DEPTH was also scored as it runs after a scan, with the piece, series, and outline fits (Extended Data Fig. 4; 313 of the 315 sections, on two of which the tissue finder found no section). As a check against DeepSlice’s own definition of its ground truth, every route was also scored against the average of all seven operators’ anchorings, each operator against the average of the other six, and DEPTH and DeepSlice against all seven. DEPTH again had the lowest median error.

DeepSlice 1.2.8 (PyPI; weights as distributed, TensorFlow 2.21, CPU) was run on each brain’s sections in one folder, with predict(ensemble = false or true, section_numbers = true) followed by propagate_angles(), the settings of its published single-network and ensemble runs. Three of the seven brains were DeepSlice’s validation set, used to choose its networks. DEPTH ran under Python 3.10 with NumPy 1.26.4, SciPy 1.15.3, and ONNX Runtime 1.23.2. Timing was measured on a desktop (Intel i9-14900K, 8 threads, two worker processes) and on the scanner’s mini PC.

### DEPTH damage benchmark

Each of DeepSlice’s 315 test images was cut and damaged in seven ways: intact; hemispheres apart (each turned, some face down); four pieces (cortical halves and olfactory bulbs); one hemisphere; a wedge of 30–60% of the tissue removed; tears and holes; hemispheres apart with tears and holes. Damage was applied to the image and to its per-pixel CCF labels identically, such that every remaining pixel keeps its exact reference point. Every image was placed on its own (no series step), with its pixel size unknown. DEPTH’s pixels were scored with the placement of the piece DEPTH read them in, and also with its one placement per image. DeepSlice 1.2.8^41^ (one network, and the two-network ensemble) was run on the same images and gives one placement per image (314 images per damage type).

### DEPTH ablations

Two networks were trained with the recipe of the released coordinate network (same data split, 60,000 steps, schedule, seed, and checkpoint average), each with one change. For the network without generated damage, the synthetic sections were generated again from the same seeds with no split into pieces (so no piece moved, turned, mirrored, or dropped), no fragment cut, holes, tears, edge loss, or tissue lost round the ventricles, and the same operations were left out of the damage applied to the Allen sections. Rotation and face-down mounting of the whole section, warps, staining and brain variation, folds, debris, and bubbles were kept. For the single-plane head, the dense coordinate and uncertainty outputs were replaced by a head that regresses, from the pooled encoder features, the atlas point of the image center and the two in-plane vectors (nine numbers) and one error scale per image. The loss of equation (3) was taken on the coordinates this plane gives the tissue cells, and the placement is the head’s plane. The two networks and the released one were scored identically on the expert ground truth and the damage benchmark, each image on its own (no series step) from the averaged weights in floating point. The released network’s errors here therefore differ slightly from those of the shipped, quantized network run as distributed. The medians and the tests are given with Fig. 3b.

### DEPTH-slide

DEPTH-slide groups the tissue on a slide into sections. The input is the slide overview at 25 µm per pixel, with glass set to 0 and bright tissue (99.5th percentile) to 1. The network is a residual U-Net trained from scratch (12.8 M parameters; stem of 32 channels, five encoder stages to 1/32 with 64–256 channels, two dilated residual blocks at the bottom, a decoder to 1/2 with skip connections) with four outputs at full resolution, in the manner of Panoptic-DeepLab, namely a tissue logit, a heatmap of section centers (a Gaussian of σ = 10 pixels at each section’s mean pixel), and each tissue pixel’s offset to its section’s center, so that all of a section’s pieces point at one center however far apart they lie. The losses are binary cross-entropy plus Dice for tissue, a weighted squared error for the heatmap, and smooth-L1 for the offsets. Pixels whose hand-made truth is unsure are left out.

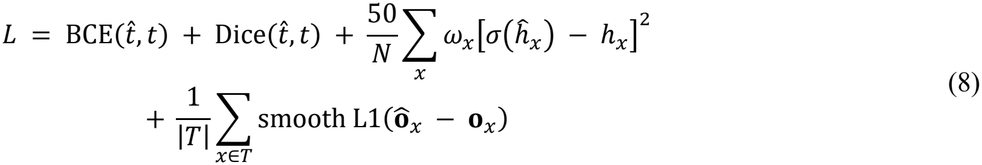

where ℎ*_x_* = max*k* exp(−‖*x* − *c_k_*‖²/2 *σ*²) is the center heatmap of the sections’ centers *c_k_* (*σ* = 10 pixels), *o_x_* the offset from tissue pixel *x* to its section’s center and *T* the tissue pixels; *ω_x_* = 1 + 20 ℎ*_x_* weights the centers, offsets are in units of 100 pixels, the smooth-L1 loss (*β* = 0.05) is summed over the two components, and *σ* is the logistic function; Dice is computed per image and averaged over the batch, and every average runs over the pixels learned from (all pixels of a synthetic slide, the pixels with a sure truth on a real one). Sections are formed by voting. The centers are the heatmap’s peaks, each tissue pixel goes to the center its offset points at (within 60 pixels), each connected piece then goes wholly to the section most of it voted for (unless several sections each hold at least 20% of it along short borders, as touching sections do), a section lying inside another joins it, and sections under 0.375 mm² are dropped as debris. A tissue pixel’s vote is

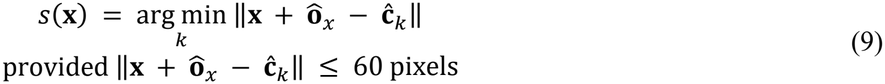

with ĉ*_k_* the heatmap’s peaks (local maxima within 41 pixels and at least 0.2). Each piece of tissue found on the slide (below) goes to the section most of its tissue lies in. Training used 50,000 steps, a batch size of 8, 768 × 768-pixel crops, AdamW (learning rate 10⁻³, weight decay 10⁻⁴, one-cycle schedule) and bf16 mixed precision, and took 7.2 h on one RTX 5090. Of the samples, 70% were synthetic slides laid out on the fly from 1,600 rendered training brains (sections cut at random angles, warped per animal, stained variably, with hemispheres, bulbs, cortical sheets, and cerebellum torn apart and laid beside or against their neighbors, and dust, haze, bubbles, vignetting, blur, and noise), and 30% were crops of eight slides of our own (153 sections, grouped by hand). Evaluation is on the sections as the pipeline places them, that is the pieces found on the slide grouped by the model, then the stray joins, which placement automatically runs first (a section under half its slide’s median area that DEPTH’s series step reads off the series line, where its neighbors in the series lie behind the olfactory bulbs, joins the section with the nearest box on its slide if the two together are no larger than 1.2 times that median, as a section a piece came off is short of it). A true section is exact when one found section holds at least 80% of it and is at least 80% that section. A false join is a found section holding at least 20% of each of two true sections, a missed join a true section with at least 20% in each of two found sections, and a section is missed when under half of it is found. The test sets were four slides of our own never trained on (76 sections) and 80 Allen slides (751 sections; real Allen sections laid out as on a slide, none trained on). The pipeline grouped 67 of the 76 sections of our held-out slides exactly, and 664 of the 751 on the Allen slides. Two candidate models tied on the selection sets (synthetic validation, the tuning slides, Allen validation slides, and eight further slides of our own). The one released was chosen after both were scored on the test sets.

### DEPTH from slides to placed sections

DEPTH runs on its own, on slide images from any microscope, and is called by FathomScan in its one-click mode. Either way it works on the stitched images of one or more slides of a series. Sections are found as connected tissue brighter than the glass and numbered in reading order across the slides, all slides of a series turned alike (the majority of their own turns). The pieces found are grouped into sections by DEPTH-slide (above), and two halves of one section are registered onto the mirror image of each other across their cut edges. Each section is rotated upright and registered to its neighbors, so that only the series as a whole needs an orientation. DEPTH (above) places the sections, which are numbered from the anterior end. A section mounted face down is found by registering it to the sections up to three places along the series and comparing their left–right differences. It is turned over only when the evidence exceeds chance by four standard errors.

### Outline fit to the tissue ("snap")

The atlas’s outer outline is bent onto the tissue’s edge by a thin-plate spline and its inside follows. Where the hemispheres lie apart, each side gets its own warp and the gap stays empty. A point moves only to a clean edge, up to 0.6 mm outward and 0.2 mm inward (0.5 mm where at least four of its seven neighbors are as deep, a band rather than a tear), points that move unlike their neighbors are dropped, and the fit is kept only if the atlas then covers the tissue better (Dice) with its regions matching the image’s structure no worse (correlation ratio of image intensity by atlas region). *Torn pieces.* A piece partly torn from an intact section (found from cracks in the tissue joined by a bright ridge cut, at least 0.6 mm across its joint) is left where it lies and fitted with its own part of the atlas (its own placement, turned and shifted into the atlas left uncovered, then snapped). It is kept unless the overlap is worse by 0.003 or the structure by 0.005.

### During the scan

With *Then register the brain sections to an atlas*, a background process (one thread, low priority while the stage moves) receives each slide as its stitched files are closed, finds and assembles its sections, reads them with DEPTH, and keeps the images the later steps need. After the scan the window opens on all slides, places the series from the kept readings, checks faces, fits outlines in six worker processes, and rebuilds the brain.

### Outputs

The default atlas is the Kim lab’s unified mouse brain atlas^62^ at 20 µm in CCFv3 space, from the BrainGlobe atlas repository^63^. Per section, region, and hemisphere it writes area, mean intensity per channel, cells (local maxima above a multiple of the pixel noise) and, for each marker channel, cells positive for it (top-hat signal at the cell above a multiple of that channel’s noise), their percentage and density, and cells positive for all markers. The brain is rebuilt on a 20-µm grid, each voxel filled from the nearest section along that section’s own plane. Placements are also written for QuickNII and VisuAlign^35,36^. Every placement can be corrected by hand.

### Whole-brain series

The specimens (the 61-, 77-, and 47-section series from Camk2a-Cre × Ai203 mice, the 64- and 80-section series from Camk2a-Cre × Ai236 mice, and the 65-section series from a Camk2a-Cre × TIGRE2-RiboL1-jGCaMP8s-IRES-tTA2 mouse; Animals and specimens) were one brain cut coronally at 100 µm from the olfactory bulb to the dorsal hippocampus, every section mounted in order on four slides (our reference series, 61 sections); a whole brain, 77 sections on four slides from the olfactory bulb to the cerebellum (150-µm sections); a whole brain of 64 sections on four slides (Fig. 4f,h, Fig. 6c and Extended Data Fig. 2c,d; registered from its stitched images by DEPTH (the outline fit refined, followed out to corners of tissue beyond the atlas, each olfactory bulb half fitted to its own bulb, and its thin bands over the glass emptied), as after a scan); a whole brain of 65 sections on four slides from the olfactory bulb to the hindbrain, AAV1-S5E2-ChrimsonR-tdTomato injected aimed at Cg1/Cg2 (Fig. 6a,b,d; registered by DEPTH as after a scan; mouse line, virus, and coordinates in Animals and specimens; 150-µm sections; its tdTomato measured as red over each section’s unlabeled tissue); and a second series of 47 sections on four slides, from AP 3.6 mm back (150-µm sections). After one click on *Find, scan and register* (all series except the reference series, which was scanned before this function existed), the holder was surveyed for tissue on a free-running camera, the tissue found was scanned at 4× (385/473/568 nm at 5/50/200 ms, 2 × 2 binning, focus frames 3 ms), each slide was prepared during the scan, and the series was placed, checked for face-down sections, outline-fitted, and rebuilt after it, on the mini PC with the images on its internal drive. Times were read from the program’s log. For repeat runs, a sixth brain of 80 sections on four slides (AP 0 to 12.2 mm; Camk2a-Cre × Ai236) was run three times from the click with the released code (385/473/568 nm at 4/10/20 ms, the speed benchmarks’ exposures), the slides left in place, each click beginning with its own automatic focus on a section. The time from the click to the 3D brain and the sections placed are from each run’s log. The steps after the last field (the last slide’s DEPTH reading, the series step, face-down check, outline fit, and 3D rebuild) are timed from the last stitched files written. In each repeat run all 80 sections were found and placed with no manual step. Between runs, each section’s AP position differed by a median of 59 µm (90th percentile 137 µm; the sections lie about 150 µm apart) and the brain’s cutting angles by less than 0.25°. The pieces of five olfactory-bulb sections were grouped differently in one run, and the face-down calls agreed for 75 of the 80 sections.

### Expert landmarks on our sections

The reference sections, 32 of one brain that was not used to set any placement rule, range from the olfactory bulbs to the posterior brain. Each was cut from the slide’s DAPI image (10.14 µm per pixel, with 0.3 mm of glass around it) and registered as it lay. No image was mirrored. Four scientists, here called experts, registered the sections without seeing any automatic placement other than the starting guess below, in two steps. Each section was assigned to two of them, who registered it independently and from independently jittered starts, and both registrations of 27 of the 32 sections were returned (8 in a first round and 19 in a second). In QuickNII (QuickNII-ABAMouse-v3-2017; Allen CCFv3 2017, 25 µm) they set each section’s plane, that is its AP position, both cutting angles, and its in-plane position, rotation, and scale. Each section opened at DeepSlice’s prediction (version 1.2.8, mouse model, ensemble, angles shared across the series, even spacing) moved at random (standard deviations 150 µm in AP and in-plane position, 2° in each cutting angle and in the in-plane rotation, 4% in width and height), so that every parameter had to be set by hand. Both experts started near the same prediction, so any pull toward the start could only bring them closer to each other, which disfavors DEPTH in the comparison. Each section was then refined in a browser tool written for this purpose (Code availability) that shares no code with DEPTH. It cuts the annotation volume (BrainGlobe allen_mouse_25um v1.2) at QuickNII’s plane, moves and scales the atlas of each separate piece of tissue on its own (pieces of at least 1 mm², found from the image alone; a piece can be split along a drawn line), and bends the atlas locally through points the maker places (displacements interpolated by Gaussian radial basis functions; reach 0.8 mm unless changed). The tool records each section’s final labels, the time spent, a confidence (high, medium, or low), and any pieces left unplaced. The labels, recomputed independently from the saved placement, matched the tool’s pixel for pixel. The refined labels give the borders drawn in Fig. 4g. Agreement was scored with the planes alone, as in DEPTH’s evaluation (equation (7)): at each pixel of the tissue, the distance between the atlas points that two placements give it, as the median over the section. It was taken between the two experts’ QuickNII planes, and from DEPTH’s placement (the plane of each piece, without the outline fit, from FathomScan’s run on this brain) to each expert’s plane, averaged over the two. Sections in two or more pieces of at least 2 mm², or torn within one piece, were scored as damaged (12) and the others as intact (15). DEPTH’s distance was compared with the experts’ by the two-sided Wilcoxon signed-rank test, paired by section, in each group.

### Statistics

The unit of replication is the slide. Fields, seams, and runs are repeated measures within a slide. Medians are reported with 95% CIs from 10,000 bootstrap resamples, hierarchical where measurements are nested (fields, then runs within an arm; slides, then fields or blocks in Extended Data Fig. 9e)^64^. Paired comparisons use the paired t-test across interleaved runs, the Wilcoxon signed-rank test across fields or seams measured under both conditions, and the exact McNemar test for in-focus verdicts per field. Unpaired comparisons (Fig. 5k–m) use the Mann–Whitney U test. All tests are two-sided. The precision of each ground truth is reported with it. In the figures, FathomScan or DEPTH is compared with each alternative paired by the unit both were scored on (seam, field, section, or image; Wilcoxon signed-rank, Holm-corrected within each panel). These units are repeated measures within one slide or one test set. Their P values therefore describe the units measured, not a population of slides or brains. For DEPTH, the sign test over the seven test brains’ medians is the test across independent specimens. Claude (Anthropic) was used for coding assistance.

## Data availability

Example images are available at Zenodo. They are four whole-slide images of serial coronal sections of one mouse brain, on which DEPTH can be tried (https://doi.org/10.5281/zenodo.24963340), and one whole slide as FathomScan scans it at 4×, with its raw tiles, its stitched images, and its seam reference frames, together with the slide’s focus ground truth (each field’s sharpness through ±40 µm) and the records of the runs scored against it in Extended Data Fig. 9a–d (https://doi.org/10.5281/zenodo.25074999). The analysis outputs behind every figure and Supplementary Table 1 (the per-field focus errors, the seam measurements, DEPTH’s errors on the damage benchmark and the test set, its placements of our own brains, and the commercial-scanner comparison) are available at https://github.com/ryhattori/FathomScan-DEPTH-paper and will be archived at Zenodo on publication. The full raw images (FathomScan’s scans, z-stacks, and seam reference frames, the images of the acquisition-route comparison, the Olympus VS120’s scans and z-stacks with FathomScan’s scans of the same slides, and the slide series on which DEPTH was tested) are too large to deposit and are available from the corresponding author on request. The Allen Mouse Brain Atlas data and DeepSlice’s test set are available from their providers.

## Code availability

FathomScan is available at https://github.com/ryhattori/FathomScan and DEPTH at https://github.com/ryhattori/DEPTH, both under GPL-3.0, with illustrated user manuals at https://ryhattori.github.io/FathomScan/ and https://ryhattori.github.io/DEPTH/. DEPTH’s network weights come with DEPTH, those of DEPTH-section under the DINOv3 License. DEPTH’s training code, its synthetic-section and synthetic-slide generators, and the training configurations of the four shipped networks are available at https://github.com/ryhattori/DEPTH-training. The scripts download the Allen data, and the DINOv3 weights from which the encoder starts, from their providers, under their own terms. The analysis scripts, the replay of focus strategies, and the figure code are available at https://github.com/ryhattori/FathomScan-DEPTH-paper. On publication, the versions of the four repositories used here will be archived at Zenodo.

## Acknowledgements

This research was supported by the National Institutes of Health (NIH Director’s New Innovator Award, DP2EY038812) and the Simons Foundation (SFARI Bridge to Independence Award) to R.H. E.L. was supported by the Cornelia T. and Glenn W. Bailey Foundation Fellowship, and A.A.A. by the Wertheim Graduate Research Fellowship. We thank Alex Velong of the Advanced Light Microscopy Core at the Wertheim UF Scripps Institute for collecting the Olympus VS120 benchmark data, Mariko Hattori for preparing the brain sections, the authors of DeepSlice for releasing their ground-truth alignments, and the Allen Institute for Brain Science for the Allen Mouse Brain Atlas, Connectivity Atlas, and Common Coordinate Framework.

## Author contributions

R.H. conceived the project, developed FathomScan and DEPTH, and performed the experiments and analyses. F.Z., E.L., K.S., and A.A.A. created ground-truth data for DEPTH evaluation by manually registering the atlas to brain sections. R.H. wrote the manuscript with input from F.Z., E.L., K.S., and A.A.A.

## Extended Data

**Extended Data Fig. 1.**
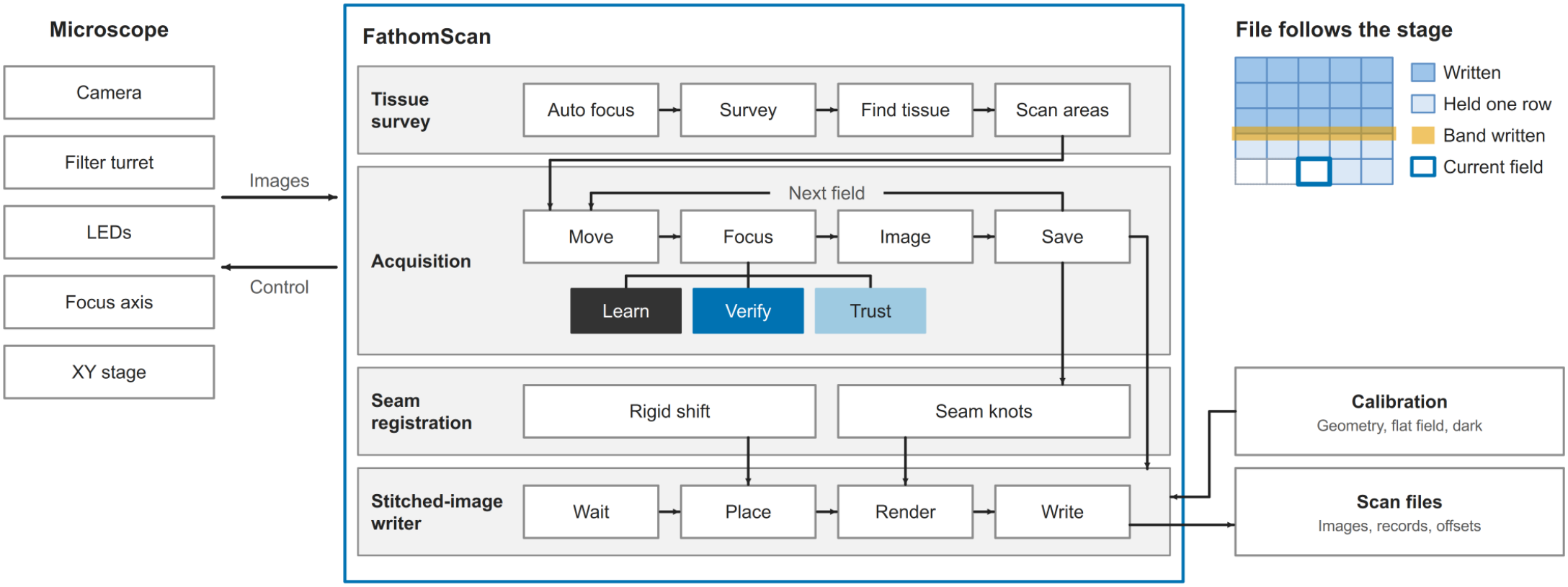
FathomScan acquires, registers, and writes the stitched image in parallel. One program on the microscope’s PC controls the stage, focus axis, LEDs, filter turret, and camera in three threads, acquisition (move; focus from the neighbors’ prediction, learned, verified, or trusted; image each channel with its LED lit only during its exposure; save), seam registration (each new seam registered on its whole overlap as soon as both fields are on disk) and the stitched-image writer (wait for a band’s fields, place them by their seams, correct dark, flat field and camera angle, blend and write the band); right, how the stitched file follows the stage, the per-objective calibration, and the files of a scan. Before acquisition, the tissue survey sets the areas to scan. Focus is found on the specimen if none has been found, the slide holder is surveyed in one channel at low resolution without the stage stopping, tissue is separated from glass, and one area per slide is passed to acquisition. The camera connects by USB3; the stage, focus axis, LEDs, and filter turret share one serial chain. The move to the next field is issued during the last readout. Seams are registered on the whole overlap of the raw frames (about 0.1 s per seam), and knots along each seam bend the blend band. The writer waits for a band’s fields and the row after them, gives each field one offset from all its seams, which is then frozen, and writes each band to the file at once; the last bands follow the last field by about 5 s. Calibration per objective comprises field size and camera angle from every seam of one scan, lamp profiles from a uniform slide, and a dark frame. The files per scan are one stitched image per channel, per-field records, acquisition settings, registered offsets and, optionally, the fields with a tile configuration.

**Extended Data Fig. 2.**
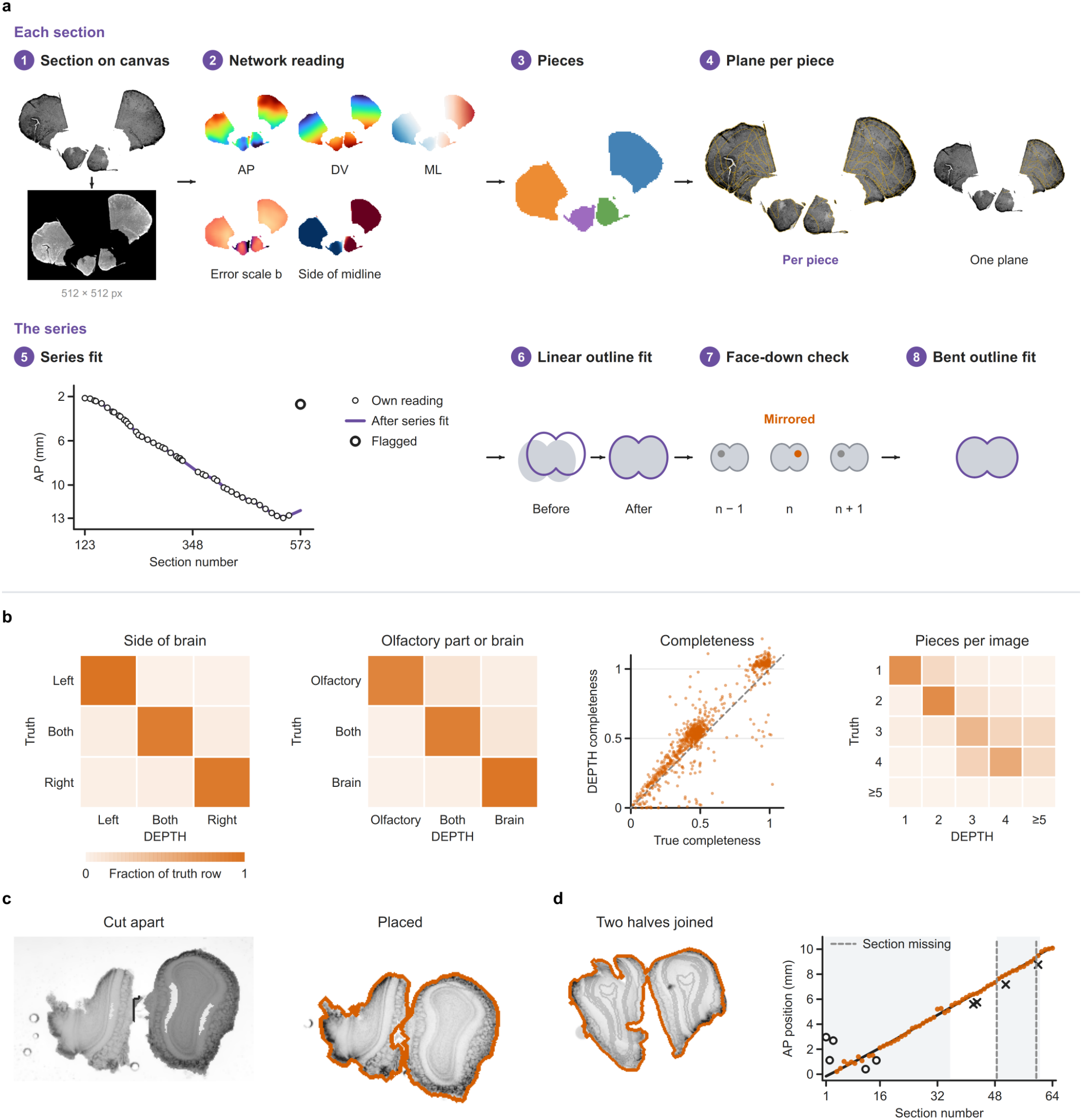
DEPTH places every piece, every section, and the whole series, and reports on each piece. **a**, For each section (top): (1) the section reduced to 25 µm per pixel on a 512 × 512 canvas; (2) the network’s reading for every part of the tissue, its atlas point (AP, DV, ML), the scale *b* of its error, and the side of the midline it resembles; (3) pieces, tissue apart, or touching where neighboring predictions’ atlas points jump by more than 350 µm (here four); (4) a robust, shear-free plane per piece, its atlas outline drawn on the tissue (error per piece, 198 µm; with one plane for the image, 2,035 µm). For the series (bottom): (5) one cutting angle for the brain and AP on a robust smooth curve in section number (one of DeepSlice’s test series, 47 sections; open, each section’s own reading; line, after the series step; vermilion, a section flagged more than 500 µm off); (6) each placement nudged until the atlas outline meets the tissue’s edge; (7) sections mounted face down found by comparing each section’s left–right differences with those of its neighbors along the series; (8) the atlas outline bent onto the tissue’s edge, each hemisphere on its own where they lie apart. All eight steps are DEPTH’s. Example in 1–4, the four-piece image of Fig. 4a. **b**, Against truth on 978 pieces of 600 synthetic sections outside training, for the side of the brain (94.3% correct), olfactory part or brain (91.5%), the number of pieces per image (74.5%), and completeness (piece area over the brain’s cross-section on its plane; dashed, equal; median absolute error 0.068, Pearson r = 0.904). In the matrices, rows are truth and columns DEPTH; numbers, counts; shading, the fraction of each row (side and part, n = 948 matched pieces; pieces per image, n = 600 images). **c**, Two pieces of one section touching on the slide (AP 2.6 mm), cut apart where the network reads two placements (left, the two sides tinted) and each placed with its own part of the atlas (right; Dice 0.967). **d**, Two boxes recognized as the hemispheres of one section (AP 1.5 mm), and, on the series line of Fig. 4f, sections estimated missing from the series (dashed, where the line steps twice the spacing); open circles, the 5 sections flagged off the line; crosses, sections found face down. Example images in c and d, from the 64-section brain of Fig. 4f.

**Extended Data Fig. 3.**
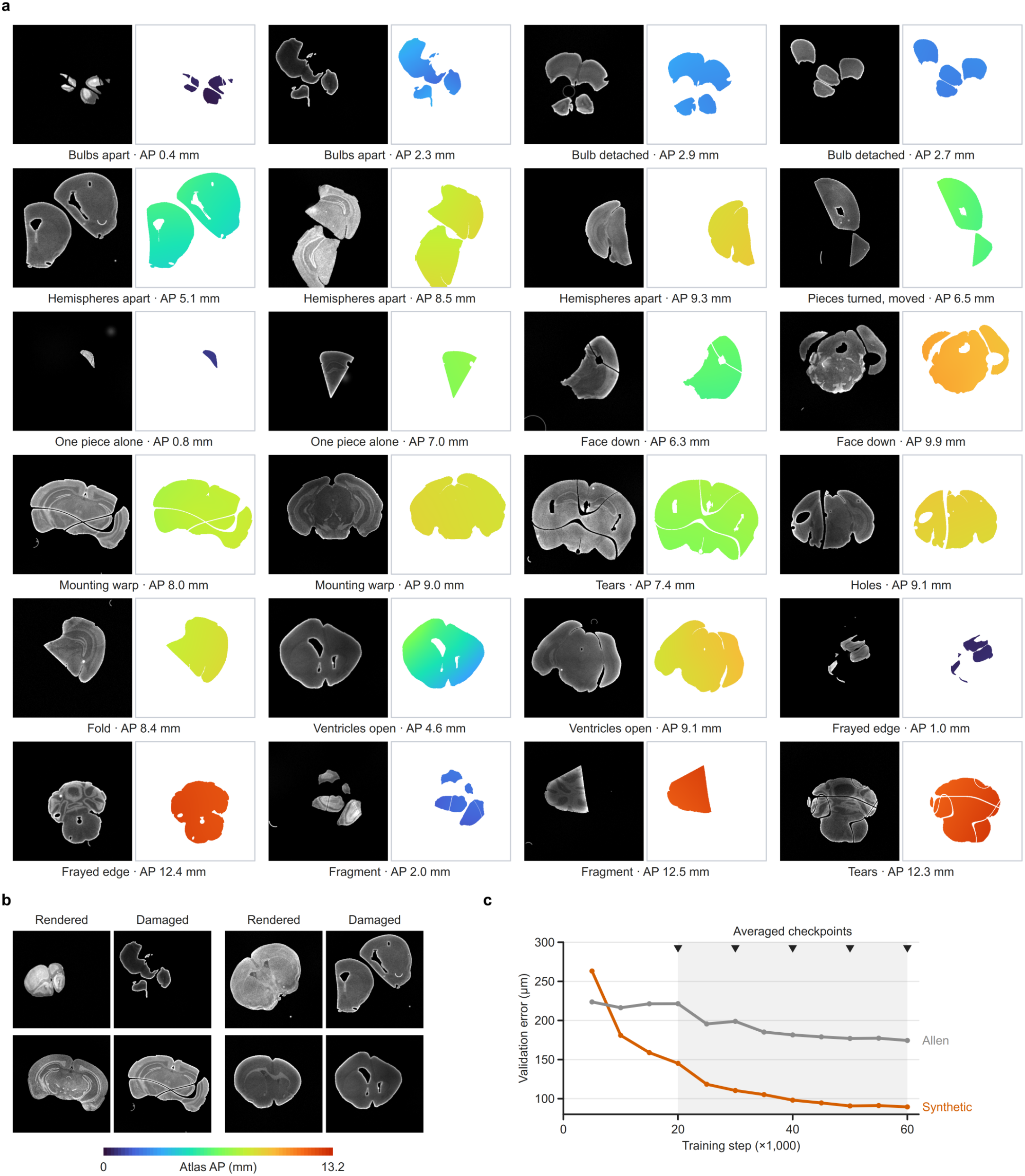
DEPTH’s generator reproduces the damage of real sections with exact labels. **a**, Twenty-four synthetic sections from DEPTH’s generator, AP 0.4–12.5 mm (each its own animal; seeds outside training and validation), each as the network sees it (512 × 512 canvas, 25 µm per pixel; an atlas plane at a random position and angle rendered as DAPI-like 4× fluorescence) beside its exact label (atlas AP, color scale in b); each kind of damage the generator makes appears at least twice (olfactory bulbs apart or detached, hemispheres apart, pieces turned and moved, one piece alone, face down, a mounting warp, tears, holes, a fold, open ventricles, a frayed edge, a fragment). **b**, Four of them rendered without damage, warp, or mirroring (the same plane and frame) beside the damaged section. **c**, Validation error during the training of DEPTH-section; each point, the median over 600 validation sections of the per-section median error of the plane fitted to the network’s output, and therefore without error bars; vermilion, 600 synthetic validation sections (exact labels); gray, 600 Allen validation sections (Allen’s own alignment as reference, with its label noise of about 50–100 µm); shaded and ▾, the five checkpoints averaged into the released network, fixed beforehand. Neither set is DeepSlice’s test set. The generator’s steps are drawn in Fig. 3a.

**Extended Data Fig. 4.**
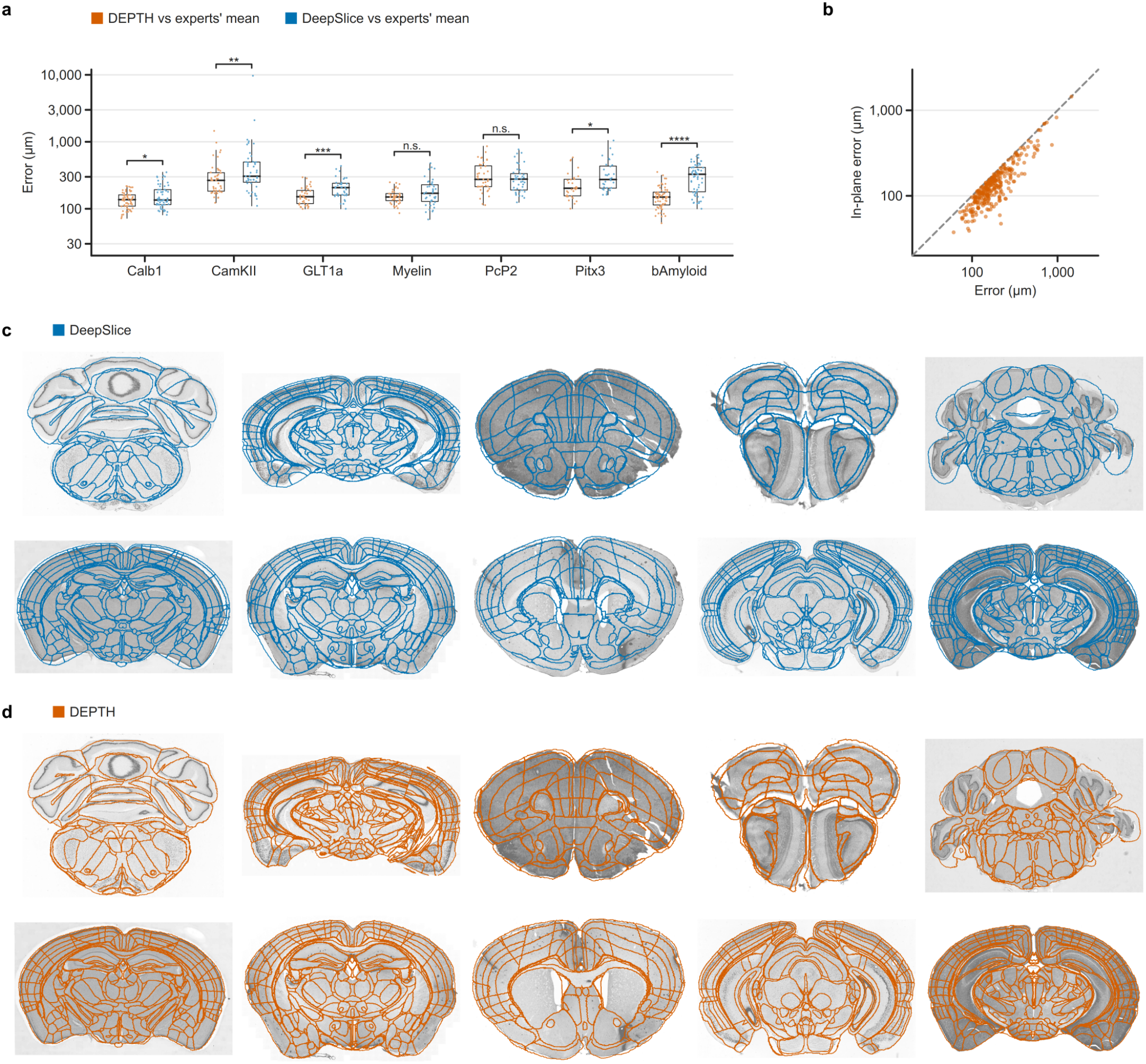
DEPTH’s full pipeline errs less overall than DeepSlice on the expert-aligned test set. DEPTH here is the network followed by the fits it runs after a scan (piece, series, and outline fits), on the 313 of the 315 sections in which it found tissue. **a**, Per-section error against the two experts’ mean, per series, for DEPTH (vermilion) and DeepSlice 1.2.8’s ensemble (blue); boxes, quartiles and median; whiskers, the furthest point within 1.5 times the interquartile range (log values); points, sections; log axis. Brackets, DEPTH against DeepSlice in each series (two-sided Wilcoxon signed-rank test paired by section, Holm-corrected over the seven series; medians and exact P, Supplementary Table 1). Over all 313 sections the medians were 169 and 229 µm (P = 1.0 × 10⁻¹³). **b**, Out of plane against in plane, each section’s error, and its error once DEPTH is given the experts’ position and both cutting angles (DEPTH’s points moved onto the experts’ plane along its normal); medians, 169 and 124 µm, indicating that most of DEPTH’s error lies within the cutting plane; dashed, equal. **c**,**d**, Ten sections chosen by a fixed rule (in each series the section whose error was closest to the network’s median there, and three of those the network placed best, at most one more per series), each on the released image with Allen CCFv3 boundaries (25-µm annotation) from DeepSlice’s placement (**c**, blue) and from DEPTH’s (**d**, vermilion), which bends the atlas onto the tissue where DeepSlice’s is one plane. Example images.

**Extended Data Fig. 5.**
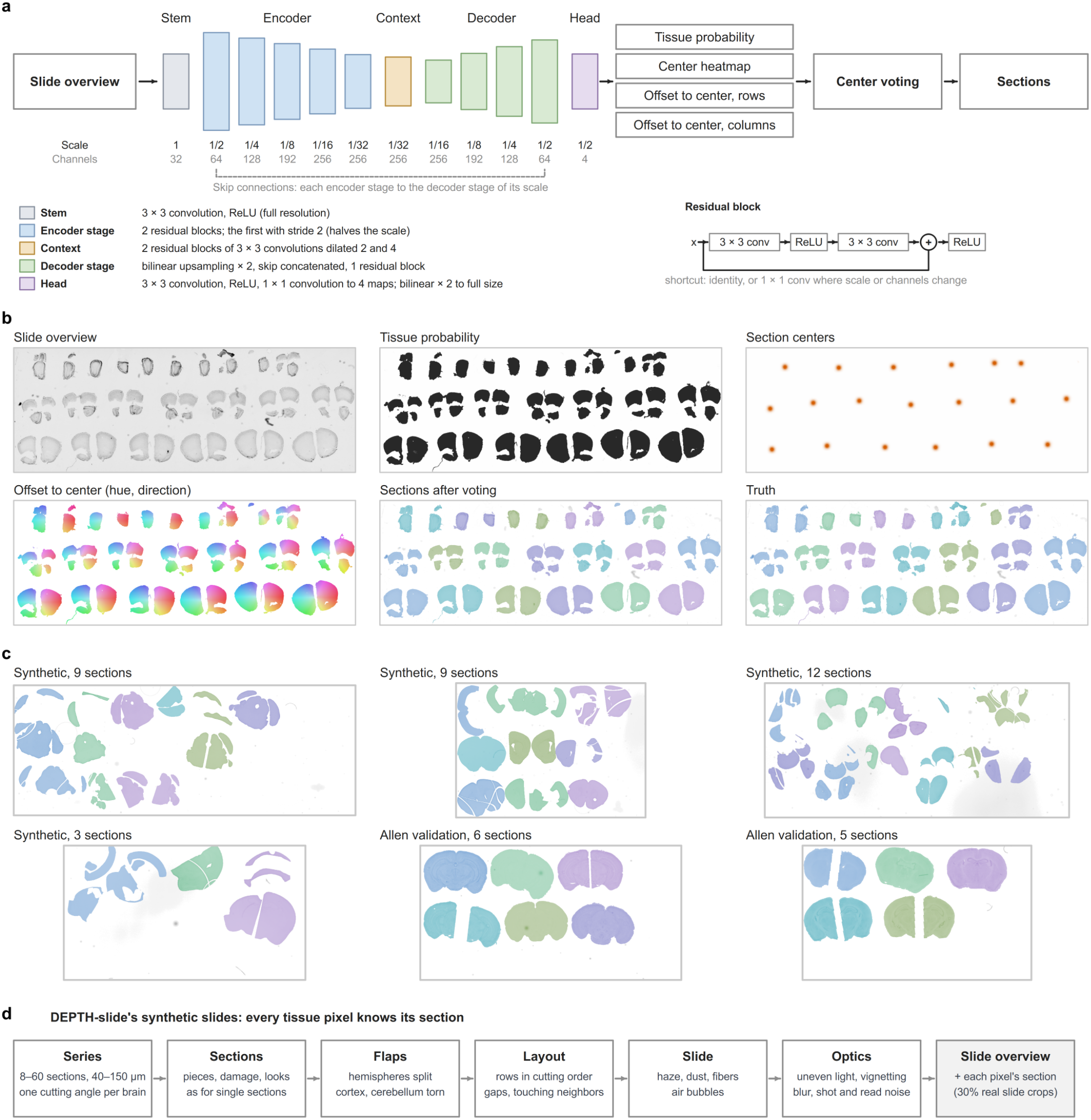
DEPTH-slide groups scattered pieces of tissue into sections. **a**, The network, from the slide overview (one channel, 25 µm per pixel) through a residual U-Net (encoder to 1/32, dilated context blocks with dilations 2 and 4, decoder to 1/2 with skip connections; 12.8 M parameters, trained from scratch) to four maps (tissue, a heatmap of section centers, and each pixel’s offset to its section’s center, in rows and in columns), and the voting that turns them into sections. **b**, The maps on one of our slides (a tuning slide, 19 sections with split hemispheres, bulbs apart, and cortical flaps), with the input, tissue probability, center heatmap, offset direction (hue), the sections after voting, and the truth; the model groups all 19 exactly. **c**, Training and validation slides with their section labels (colors, sections), four synthetic slides of the training preset, and two Allen validation slides (real Allen sections laid out as on a slide; not trained on). **d**, How a synthetic slide is made, from a series of sections to the slide’s overview, every tissue pixel labeled with its section; every parameter is in the code (Code availability). Example images in b and c.

**Extended Data Fig. 6.**
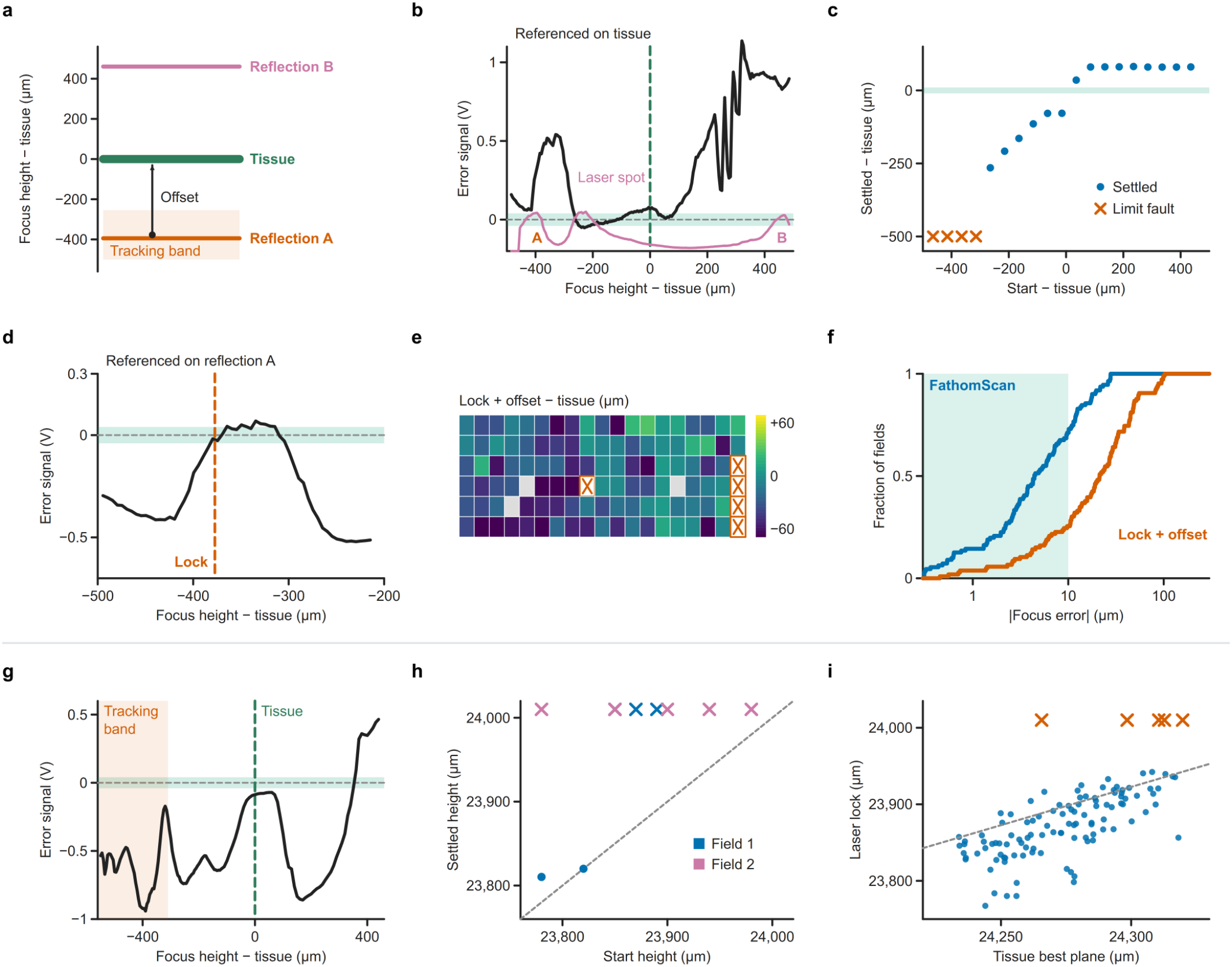
A reflection autofocus does not follow tissue on a slide. **a**, The heights that matter, the two outermost reflections at which the laser spot focuses on the camera (A and B), the tissue, and the lock on A with the fixed offset to the tissue. Shaded, the tracking band once the sensor is referenced on A; dot, the lock. **b**, The autofocus error signal referenced on the tissue, and the sharpness of the laser spot, against focus height. Green band, ±0.04 V, within which the controller reads the signal as in focus; dashed line, the tissue plane. **c**, Where a single autofocus settled from 19 starting heights with the tissue reference. Dots, settled; ×, limit fault; green band, the depth of field (±10 µm). **d**, The error signal referenced on reflection A. Dashed line, the lock, 377 µm below the tissue and approached from below; green band, ±0.04 V. **e**, Lock plus the fixed offset (377 µm), minus the ground truth, at each of 114 fields (×, no lock). 109 of 114 fields locked; the lock-to-tissue distance ranged from 350 to 480 µm; gray, no ground truth. **f**, Cumulative absolute focus error of FathomScan (n = 111 fields; median 4.4 µm) and of lock plus offset (n = 106; median 21 µm); shaded, the depth of field. **g**, Error signal at a field of the last row, negative throughout the tracking band, such that the autofocus runs to the band’s limit. Shaded, the tracking band; green band, ±0.04 V read as in focus; dashed line, the tissue plane. **h**, Autofocus retried from several starting heights at two fields (dots, settled; ×, fault). Dashed, settled height equal to start height. **i**, Lock height against the ground truth at the 109 fields that locked (Pearson r = 0.69); dashed, the offset measured at the central field; ×, the five fields that did not lock, drawn at the band’s upper limit.

**Extended Data Fig. 7.**
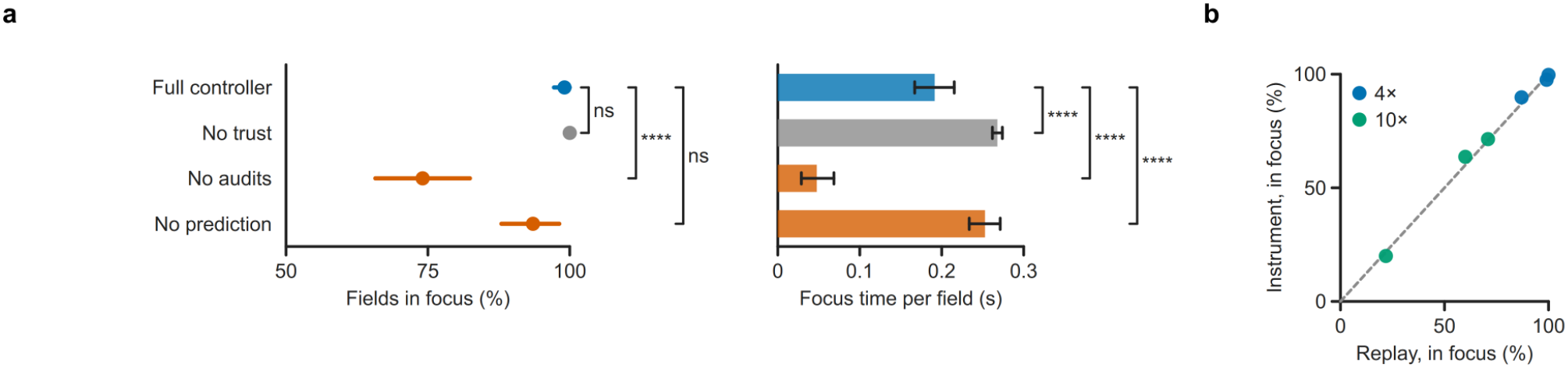
Every part of the focus controller adds accuracy or speed, and its replay predicts the instrument. **a**, The replay with FathomScan’s controller (full) and with one part removed at a time, on the saved z-stacks of 108 fields. Left, fields within the depth of field; dots, the share of fields; bars, 95% bootstrap CI. Full, 99.1% (97.2–100); no trust (every field verified), 100% (100–100), no field lost and 1 gained, P = 1; no audits, 74.1% (65.7– 82.4), 28 lost and 1 gained, P = 1 × 10⁻⁷; no prediction (a full sweep in place of each verify), 93.5% (88.0–98.1), 7 lost and 1 gained, P = 0.07 (exact McNemar test against full). Right, modeled focus time per field; bars, the mean; error bars, 95% CI. Full, 0.191 s (0.167–0.215); no trust, 0.268 s (0.262–0.274), P = 9 × 10⁻⁸; no audits, 0.048 s (0.029–0.068), P = 1 × 10⁻⁹; no prediction, 0.253 s (0.234–0.271), P = 6 × 10⁻⁵ (two-sided Wilcoxon signed-rank test paired by field, against full). ****, P < 10⁻⁴; n.s., P ≥ 0.05. **b**, The replay of FathomScan’s focus code on saved z-stacks against the instrument; blue, 4× (three settings, three interleaved scans each on 108 fields, fresh ground truth); green, 10× (55 fields); dashed, equal.

**Extended Data Fig. 8.**
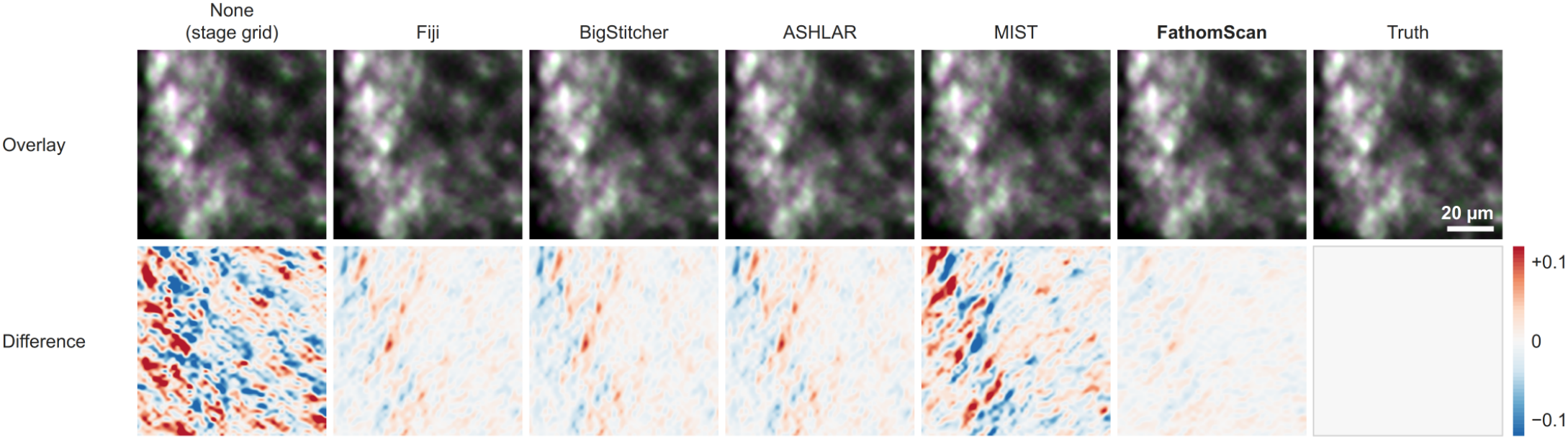
FathomScan places a seam closer to its true position than offline stitchers. Top, one tissue seam of the whole-slide scan of Fig. 5h (magenta and green, the two fields; white where they agree) placed by the stage grid alone (None), Fiji, BigStitcher, ASHLAR, MIST, and FathomScan, and at its true position. Bottom, the second field as placed minus the same field at its true position (color scale ±0.1). Placement error at this seam, in the order drawn, 1.06, 0.25, 0.25, 0.26, 0.66, and 0.16 µm; over the 46 seams with tissue on both sides, median 0.98, 0.29, 0.30, 0.21, 0.71, and 0.14 µm and worst 2.12, 0.88, 0.82, 1.58, 1.81, and 0.35 µm; r.m.s. of the difference shown, 0.066, 0.019, 0.020, 0.020, 0.044, and 0.011. Scale bar, 20 µm. Example images.

**Extended Data Fig. 9.**
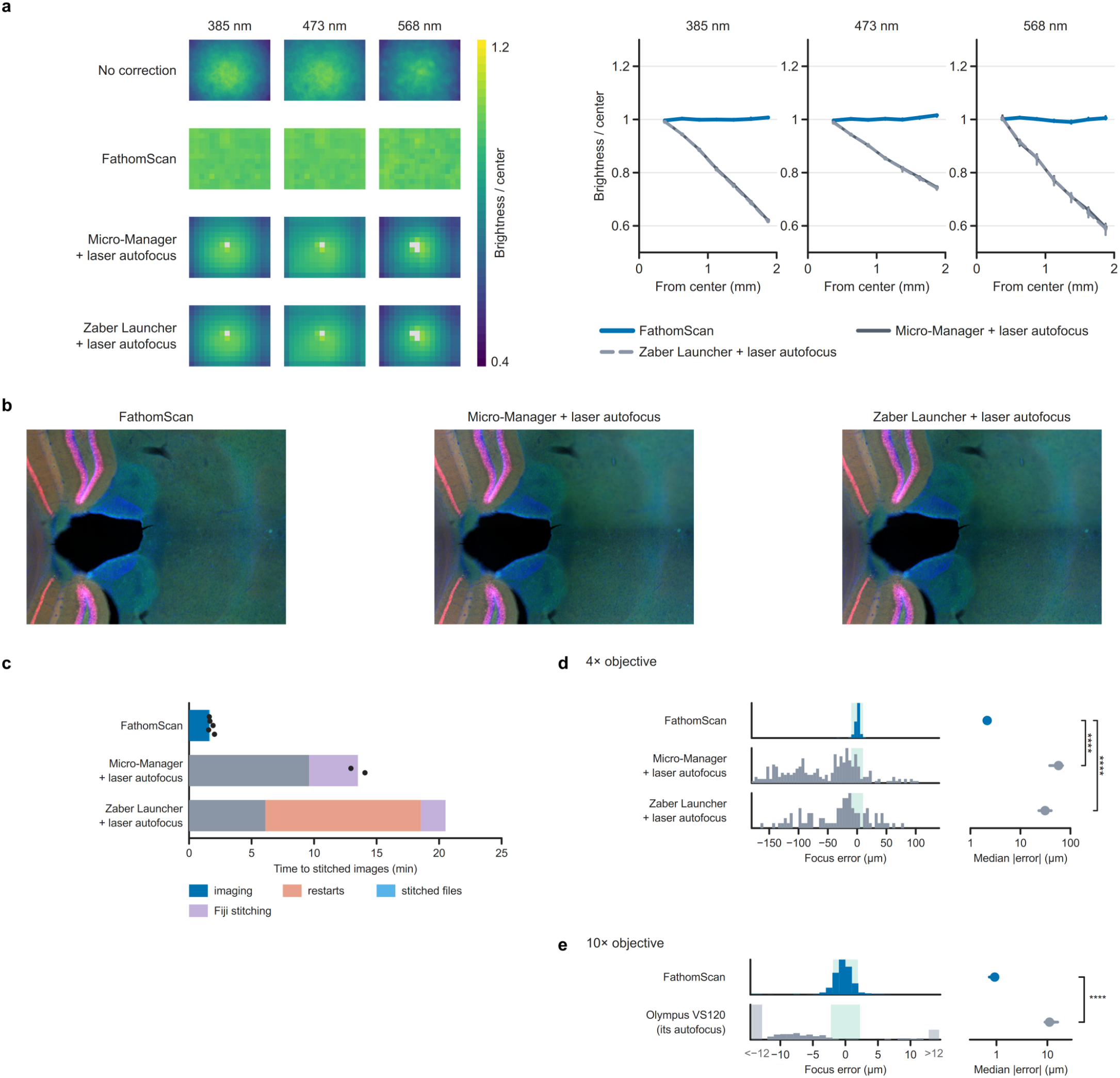
FathomScan is faster, flatter, and closer to focus than other acquisition routes on the same microscope, and closer to focus than a commercial scanner’s focus map. One whole slide (168 fields, three channels) imaged with FathomScan, with Micro-Manager, and with Zaber Launcher, the last two focusing with the microscope’s laser autofocus. **a**, Brightness across a field, relative to the field’s center, per channel. Top row, with no correction (the illumination references); below, what each route leaves (16 × 12 blocks per field, median over tissue fields; light gray, the blocks under the laser spot, left out). Mean of the four corners over the center at 385, 473 and 568 nm, no correction, 0.50, 0.65, and 0.49; FathomScan, 1.01, 1.02, and 1.00; Micro-Manager, 0.59, 0.73, and 0.56; Launcher, 0.59, 0.73, and 0.56. Right, brightness against distance from the field center (line, median; band, 95% CI). **b**, The same 2.4 × 1.8 mm where four fields meet, from each route’s delivered image. **c**, Time from start to stitched images, including restarts after autofocus faults and Fiji stitching for the two other routes; bars, medians (FathomScan, 1 min 40 s; Micro-Manager, 13 min 30 s; Launcher, 20 min 31 s); dots, runs (FathomScan, 5; Micro-Manager, 2). **d**, Focus error of every tissue field (4× objective) against z-stack ground truths taken before, between, and after the runs. Left, histograms of the fields’ errors, each scaled to its tallest bin (57%, 6%, and 8% of fields); shaded, the depth of field (±10 µm). Right, the median absolute error with its bootstrap 95% CI; FathomScan, 2.2 µm (2.0–2.3); Micro-Manager, 57.8 µm (38.5–69.5); Launcher, 31.1 µm (23.3–41.3; 102 of the 168 fields imaged). Brackets, each route against FathomScan on the fields both imaged (two-sided Wilcoxon signed-rank test paired by field, Holm-corrected over the two comparisons; P = 8.2 × 10⁻²³ and 9.5 × 10⁻¹⁶; Supplementary Table 1). Example images in b. **e**, Focus error on the four slides of Fig. 5j–m (10× objective) against each instrument’s own z-stacks, the in-focus height being the median of the peaks of four focus measures (Brenner, normalized variance, Tenengrad, and Laplacian), where at least three agreed within 6 µm: FathomScan’s scanned heights (516 tissue fields) and the heights that the Olympus VS120’s focus map set for its z-stacks, a map made anew for the stacks and separate from that of its scan, with fields clearly out of focus refocused by the operator, which favors the VS120 (283 tissue blocks of 0.49 mm). The VS120’s stacks span ±12 µm, so errors beyond 12 µm are counted at the ends for both (light bars; 3 FathomScan fields and 131 VS120 blocks). Left, histograms, each scaled to its tallest bin; shaded, each objective’s depth of field (±1.9 and ±2.2 µm). Right, the median |error| with its hierarchical bootstrap 95% CI (slides, then fields or blocks); FathomScan, 0.92 µm (0.72–1.04); the VS120, 11.0 µm (9.0 to beyond 12, arrow). Bracket, two-sided Mann–Whitney U test (P = 3.8 × 10⁻¹¹⁴; Supplementary Table 1).

**Supplementary Table 1.** Statistics of the comparisons drawn in the figures. Two-sided Wilcoxon signed-rank tests paired by the unit both methods were scored on; Holm-adjusted within each panel. Units are repeated measures within one slide or one test set. Fig. 3c,d show DEPTH’s single-plane estimate and Extended Data Fig. 4a DEPTH as it runs after a scan. Fig. 5k–m: unpaired, two-sided Mann–Whitney U tests, Holm-adjusted over their five tests.

| **Panel** | **Comparison** | **n** | **Median (FathomScan / DEPTH)** | **Median (other)** | **Better in** | **P** | **P (Holm)** |
|---|---|---|---|---|---|---|---|
| Fig. 5h | seam placement error (µm), FathomScan vs None (stage grid) | 285 seams | 0.211 | 0.713 | 229/285 | 1.4e-29 | 5.6e-29 |
| Fig. 5h | seam placement error (µm), FathomScan vs fiji | 285 seams | 0.211 | 0.362 | 215/285 | 5.9e-21 | 5.9e-21 |
| Fig. 5h | seam placement error (µm), FathomScan vs bigstitcher | 285 seams | 0.211 | 0.397 | 231/285 | 4.4e-29 | 1.3e-28 |
| Fig. 5h | seam placement error (µm), FathomScan vs ashlar | 285 seams | 0.211 | 0.542 | 220/285 | 3.4e-25 | 6.7e-25 |
| Fig. 5h | seam placement error (µm), FathomScan vs mist | 285 seams | 0.211 | 0.893 | 270/285 | 7.5e-44 | 3.8e-43 |
| Fig. 5i | absolute brightness step (%), FathomScan's references vs none, 385 nm | 384 seams | 1.47 | 8.2 | 383/384 | 1.2e-64 | 1.1e-63 |
| Fig. 5i | absolute brightness step (%), FathomScan's references vs none, 473 nm | 384 seams | 3.44 | 13.7 | 367/384 | 1.9e-63 | 1.5e-62 |
| Fig. 5i | absolute brightness step (%), FathomScan's references vs none, 568 nm | 384 seams | 1.75 | 11.6 | 367/384 | 1.6e-62 | 9.7e-62 |
| Fig. 5i | absolute brightness step (%), FathomScan's references vs basic flat, 385 nm | 384 seams | 1.47 | 2.25 | 268/384 | 1.1e-20 | 3.2e-20 |
| Fig. 5i | absolute brightness step (%), FathomScan's references vs basic flat, 473 nm | 384 seams | 3.44 | 5.65 | 259/384 | 7.9e-23 | 3.1e-22 |
| **Panel** | **Comparison** | **n** | **Median (FathomScan / DEPTH)** | **Median (other)** | **Better in** | **P** | **P (Holm)** |
| Fig. 5i | absolute brightness step (%), FathomScan's references vs basic flat, 568 nm | 384 seams | 1.75 | 13.1 | 366/384 | 1.9e-63 | 1.5e-62 |
| Fig. 5i | absolute brightness step (%), FathomScan's references vs cidre, 385 nm | 384 seams | 1.47 | 2.06 | 261/384 | 1.2e-20 | 3.2e-20 |
| Fig. 5i | absolute brightness step (%), FathomScan's references vs cidre, 473 nm | 384 seams | 3.44 | 1.6 | 105/384 | 1.9e-07 | 1.9e-07 |
| Fig. 5i | absolute brightness step (%), FathomScan's references vs cidre, 568 nm | 384 seams | 1.75 | 5.74 | 323/384 | 9.8e-50 | 4.9e-49 |
| Extended Data Fig. 9d | absolute focus error (µm), FathomScan vs Micro-Manager, laser autofocus | 132 tissue fields | 2.06 | 59.9 | 126/132 | 4.1e-23 | 8.2e-23 |
| Extended Data Fig. 9d | absolute focus error (µm), FathomScan vs Zaber Launcher, laser autofocus | 86 tissue fields | 1.93 | 31.1 | 84/86 | 9.5e-16 | 9.5e-16 |
| Extended Data Fig. 9e | absolute focus error (µm), FathomScan's scan vs the VS120's focus map (Mann–Whitney U) | 516 / 283 fields or blocks | 0.92 | 11.0 | – | 3.8e-114 | 3.8e-114 |
| Fig. 3c | distance (µm), DEPTH vs to expert 1, other expert | 315 sections | 187 | 223 | 198/315 | 1.3e-06 | 2.6e-06 |
| Fig. 3c | distance (µm), DEPTH vs to expert 1, intermediates | 315 sections | 187 | 239 | 214/315 | 4.1e-12 | 1.2e-11 |
| Fig. 3c | distance (µm), DEPTH vs to expert 1, novices | 315 sections | 187 | 283 | 263/315 | 1e-32 | 8.4e-32 |
| Fig. 3c | distance (µm), DEPTH vs to expert 1, DeepSlice single | 315 sections | 187 | 310 | 255/315 | 3.4e-33 | 3.1e-32 |
| Fig. 3c | distance (µm), DEPTH vs to expert 1, DeepSlice ensemble | 315 sections | 187 | 260 | 211/315 | 1.4e-16 | 5.7e-16 |
| Fig. 3c | distance (µm), DEPTH vs to expert 2, other expert | 315 sections | 199 | 223 | 192/315 | 3.9e-06 | 3.9e-06 |
| Fig. 3c | distance (µm), DEPTH vs to expert 2, intermediates | 315 sections | 199 | 277 | 251/315 | 3.7e-28 | 2.2e-27 |
| Fig. 3c | distance (µm), DEPTH vs to expert 2, novices | 315 sections | 199 | 295 | 263/315 | 1.9e-33 | 1.9e-32 |
| Fig. 3c | distance (µm), DEPTH vs to expert 2, DeepSlice single | 315 sections | 199 | 305 | 248/315 | 1.7e-28 | 1.2e-27 |
| Fig. 3c | distance (µm), DEPTH vs to expert 2, DeepSlice ensemble | 315 sections | 199 | 261 | 224/315 | 9.1e-19 | 4.6e-18 |
| Fig. 3d | placement error (µm), DEPTH vs DeepSlice 1.2.8 ensemble, region olfactory frontal | 15 sections | 344 | 275 | 7/15 | 0.33 | 0.33 |
| Fig. 3d | placement error (µm), DEPTH vs DeepSlice 1.2.8 ensemble, region forebrain | 168 sections | 142 | 230 | 137/168 | 5.6e-20 | 1.7e-19 |
| Fig. 3d | placement error (µm), DEPTH vs DeepSlice 1.2.8 ensemble, region posterior | 132 sections | 167 | 217 | 88/132 | 5.2e-06 | 1e-05 |
| Fig. 3d | placement error (µm), DEPTH vs DeepSlice 1.2.8 ensemble, series Calb1 | 58 sections | 124 | 135 | 41/58 | 0.00023 | 0.0007 |
| Fig. 3d | placement error (µm), DEPTH vs DeepSlice 1.2.8 ensemble, series CamKII | 47 sections | 229 | 306 | 36/47 | 3.2e-05 | 0.00016 |
| Fig. 3d | placement error (µm), DEPTH vs DeepSlice 1.2.8 ensemble, series GLT1a | 36 sections | 139 | 207 | 33/36 | 4.3e-07 | 2.6e-06 |
| Fig. 3d | placement error (µm), DEPTH vs DeepSlice 1.2.8 ensemble, series Myelin | 41 sections | 142 | 170 | 27/41 | 0.03 | 0.061 |
| Fig. 3d | placement error (µm), DEPTH vs DeepSlice 1.2.8 ensemble, series PcP2 | 41 sections | 248 | 277 | 17/41 | 0.5 | 0.5 |
| Fig. 3d | placement error (µm), DEPTH vs DeepSlice 1.2.8 ensemble, series Pitx3 | 32 sections | 197 | 274 | 24/32 | 9.1e-05 | 0.00036 |
| **Panel** | **Comparison** | **n** | **Median (FathomScan / DEPTH)** | **Median (other)** | **Better in** | **P** | **P (Holm)** |
| Fig. 3d | placement error (µm), DEPTH vs DeepSlice 1.2.8 ensemble, series bAmyloid | 60 sections | 118 | 328 | 54/60 | 1.4e-10 | 9.6e-10 |
| Fig. 4b | placement error (µm), DEPTH per piece vs DeepSlice 1.2.8, damage intact | 314 images | 167 | 274 | 256/314 | 1.5e-31 | 1.5e-31 |
| Fig. 4b | placement error (µm), DEPTH per piece vs DeepSlice 1.2.8, damage midline split | 314 images | 184 | 2.77e+03 | 312/314 | 1.7e-51 | 1e-50 |
| Fig. 4b | placement error (µm), DEPTH per piece vs DeepSlice 1.2.8, damage four piece | 314 images | 192 | 2.65e+03 | 310/314 | 2.8e-51 | 1.1e-50 |
| Fig. 4b | placement error (µm), DEPTH per piece vs DeepSlice 1.2.8, damage one hemisphere | 314 images | 179 | 1.99e+03 | 313/314 | 6.2e-52 | 4.3e-51 |
| Fig. 4b | placement error (µm), DEPTH per piece vs DeepSlice 1.2.8, damage fragment | 314 images | 208 | 2.33e+03 | 304/314 | 2e-48 | 6.1e-48 |
| Fig. 4b | placement error (µm), DEPTH per piece vs DeepSlice 1.2.8, damage tears holes | 314 images | 167 | 300 | 270/314 | 4.7e-38 | 9.4e-38 |
| Fig. 4b | placement error (µm), DEPTH per piece vs DeepSlice 1.2.8, damage combined | 314 images | 190 | 2.62e+03 | 308/314 | 1.8e-51 | 1e-50 |
| Fig. 4e | atlas distance (µm), DEPTH to the experts vs expert to expert, intact sections | 15 sections | 268 | 399 | 11/15 | 0.030 | 0.030 |
| Fig. 4e | atlas distance (µm), DEPTH to the experts vs expert to expert, damaged sections | 12 sections | 266 | 298 | 10/12 | 0.0049 | 0.0098 |
| Fig. 4c | placement error (µm), DEPTH per piece vs one placement per image, damage midline split | 314 images | 184 | 405 | 307/314 | 6.1e-52 | 1e-51 |
| Fig. 4c | placement error (µm), DEPTH per piece vs one placement per image, damage four piece | 314 images | 192 | 455 | 308/314 | 5e-52 | 1e-51 |
| Fig. 4c | placement error (µm), DEPTH per piece vs one placement per image, damage combined | 314 images | 190 | 488 | 311/314 | 6.2e-53 | 1.8e-52 |
| Fig. 3d | series medians lower for DEPTH (sign test over the test brains) | 7 brains |  |  | 7/7 | 0.016 |  |
| Extended Data Fig. 4a | placement error (µm), DEPTH as it runs after a scan vs DeepSlice 1.2.8 ensemble, series Calb1 | 58 sections | 137 | 135 | 37/58 | 0.0082 | 0.025 |
| Extended Data Fig. 4a | placement error (µm), DEPTH as it runs after a scan vs DeepSlice 1.2.8 ensemble, series CamKII | 47 sections | 266 | 306 | 35/47 | 0.00083 | 0.0041 |
| Extended Data Fig. 4a | placement error (µm), DEPTH as it runs after a scan vs DeepSlice 1.2.8 ensemble, series GLT1a | 36 sections | 152 | 207 | 29/36 | 2.3e-05 | 0.00014 |
| Extended Data Fig. 4a | placement error (µm), DEPTH as it runs after a scan vs DeepSlice 1.2.8 ensemble, series Myelin | 41 sections | 150 | 170 | 26/41 | 0.053 | 0.11 |
| Extended Data Fig. 4a | placement error (µm), DEPTH as it runs after a scan vs DeepSlice 1.2.8 ensemble, series PcP2 | 40 sections | 275 | 267 | 17/40 | 0.16 | 0.16 |
| Extended Data Fig. 4a | placement error (µm), DEPTH as it runs after a scan vs DeepSlice 1.2.8 ensemble, series Pitx3 | 31 sections | 203 | 267 | 22/31 | 0.0036 | 0.014 |
| **Panel** | **Comparison** | **n** | **Median (FathomScan / DEPTH)** | **Median (other)** | **Better in** | **P** | **P (Holm)** |
| Extended Data Fig. 4a | placement error (µm), DEPTH as it runs after a scan vs DeepSlice 1.2.8 ensemble, series bAmyloid | 60 sections | 150 | 328 | 51/60 | 2e-09 | 1.4e-08 |
| Extended Data Fig. 4a | placement error (µm), DEPTH as it runs after a scan vs DeepSlice 1.2.8 ensemble, all series | 313 sections | 169 | 229 | 217/313 | 1e-13 |  |
| Fig. 5k | sharpness kept (%), FathomScan fields vs VS120 tissue blocks (Mann–Whitney U) | 516 / 844 | 99.8 | 68.2 | – | 3.1e-168 | 6.2e-168 |
| Fig. 5l | absolute brightness step (%) at seams in the delivered image, FathomScan vs VS120, 385 nm (Mann–Whitney U) | 3,468 / 6,936 lines | 1.17 | 3.30 | – | <1e-300 | <1e-300 |
| Fig. 5l | absolute brightness step (%) at seams in the delivered image, FathomScan vs VS120, 473 nm (Mann–Whitney U) | 3,441 / 6,905 lines | 0.69 | 3.42 | – | <1e-300 | <1e-300 |
| Fig. 5l | absolute brightness step (%) at seams in the delivered image, FathomScan vs VS120, 568 nm (Mann–Whitney U) | 3,446 / 6,912 lines | 1.39 | 4.53 | – | <1e-300 | <1e-300 |
| Fig. 5m | VS120 seam placement error (µm), seams vs midway lines (Mann–Whitney U) | 237 / 253 lines |  | 1.52 / 0.89 | – | 6.1e-13 | 6.1e-13 |

